# Phage infection triggers multi-pronged abortive infection in filamentous cyanobacterium *Ca.* “Sodalinema alkaliphilum”

**DOI:** 10.64898/2026.12.04.771307

**Authors:** Varada Khot, Marianne Haines, Rob Mesman, Ruchita Solanki, Laura van Niftrik, Marc Strous

**Affiliations:** Department of Earth, Energy and Environment, University of Calgary, Calgary, Alberta, Canada; Institute of Biodiversity, Ecology, and Evolution, Faculty of Biological Sciences, Cluster of Excellence Balance of the Microverse, Friedrich Schiller University Jena, Jena 07745, Germany; Department of Microbiology, Radboud Institute for Biological and Environmental Sciences, Faculty of Science, Radboud University, Nijmegen, The Netherlands

## Abstract

Cyanobacteria are among the most important primary producers on Earth. Their death releases the organic carbon and nitrogen that sustain food webs across ecosystems. Some cyanobacteria are multicellular and display altruistic programmed cell death, that can be triggered by viral infection. Here, we investigated rapid cell lysis in the alkaliphilic, filamentous, mat-forming cyanobacterium *Candidatus* “Sodalinema alkaliphilum”, enriched from alkaline soda lakes. Metagenomic and metatranscriptomic analyses identified a large novel cyanophage, “Sodapop”, obtained from the same lakes. Combined ‘omics analysis of the cyanophage and its host, together with transmission electron microscopy, demonstrated that cell lysis did not result from a lytic phage infection, but rather from a phage-induced programmed cell death. Time-series metatranscriptomics showed activation of CRISPR-Cas defence followed by a STAND protein, dynamins, CBASS system, and membrane disruptors. Several of the abortive infection mechanisms observed in the cyanobacteria have direct homologs in eukaryotic immune and cell-death pathways. Our findings reveal a coordinated and redundant cell-death response that can overcome potential phage anti-defence strategies, positioning programmed cell death as an evolutionarily conserved mechanism and a potentially major driver of lysis in cyanophage-host dynamics.

## Introduction

Cyanobacteria are widespread and prolific primary producers found across a diverse range of aquatic ecosystems. Through photosynthesis, they introduce inorganic carbon and nitrogen into aquatic environments, generate oxygen, and support surrounding microbial life by producing hydrocarbons and volatile organic compounds^1–3^. When cyanobacterial cells lyse, they release biomolecules on which heterotrophic bacteria thrive, directly influencing carbon turnover. Cyanobacteria also have a well-established history of use in biotechnological applications, from bioenergy to the production of nutritional supplements, dyes, and pharmaceutical compounds^4–8^. Conversely, some cyanobacterial species can become problematic for aquatic and mammalian life when they form widespread blooms in oceans and freshwater lakes, by releasing toxic compounds. Moreover, the decay of these blooms leads to hypoxic conditions in the water column, contributing to the formation of “dead zones” in aquatic ecosystems^9–11^. Phytoplankton blooms, including those formed by cyanobacteria, have increased in several coastal and lake regions over the past two decades^12^ and are expected to grow with rising global temperatures^13,14^. In every context, the death and lysis of cyanobacteria has a profound impact on the local and global ecosystem, which they support. Cyanobacteria can die through phage infection, grazing by protists or zooplankton, or stress-induced programmed cell death^15–20^.

Viral (phage) infections of cyanobacteria and their impact on the ecosystem have been extensively studied in marine environments and to a lesser extent in freshwater ecosystems^15,21–23^. These infections can either be lytic, causing host cells to lyse, or lysogenic, where viral genomes integrate into the host genome. Lytic infections are important modulators of the carbon flux (the “viral shunt”^24–26^) It can also reprogram host metabolism using auxiliary metabolic genes (AMGs)^27^. A well-known example of an AMG is a gene encoding for the essential protein D1 in photosystem II (psbA) carried by marine *Prochlorococcus* and *Synchecoccus* phages^28,15,21^. This protein enables the phage to maintain photosynthetic capabilities in these widespread cyanobacteria during phage infection.

To defend against viral infection, bacteria and archaea have evolved a range of mechanisms, including adaptive immune responses such as CRISPR-Cas, as well as “innate” responses such as modification of membrane receptors, restriction-modification systems, and abortive infection, a form of programmed cell death that halts metabolism and drives infected cells into dormancy or death, preventing viral proliferation. Toxin-antitoxin systems are the best characterised abortive infection mechanism, but many more recently discovered antiviral defence systems, including CBASS, Pycsar, Thoeris, Gabija, and AVAST, also trigger abortive infection^29–31^. Notably, many of these systems are co-located on “defense islands” in the genome^32^.

Programmed cell death is a fundamental type of strategy, used across all domains of life to eliminate infected, damaged, or unnecessary cells for the benefit of the wider population or organism. Given that programmed cell death is an intrinsically altruistic mechanism, the question of how it is selected for can only be answered in the context of multicellularity, where the wider population benefits from the death of single cells^33,34^. It is also a commonly adopted strategy in biofilms, where nutrient rejuvenation, biofilm spread, and the production of extracellular DNA as a structural component of the biofilm matrix all rely on cell lysis^35^. In this context, cell death can remain spatially localised, protecting neighbouring healthy cells from unnecessary death. While this principle is best studied in the context of eukaryotic apoptosis and plant immunity, it is increasingly clear that its molecular mechanisms trace back to bacterial antiviral defence systems^36–39^. Four protein families explored in this manuscript, namely STAND NTPases, CBASS systems, dynamin, and ESCRT III like proteins, illustrate this particularly well. STAND NTPases (signal transduction ATPases with numerous domains) include the cell death sensors NLRs and APAF-1 in plants and animals, as well as antiviral STAND (Avs) proteins in bacteria and archaea, which detect phage proteins and kill the infected cell ^37^. CBASS is the evolutionary precursor of the animal cGAS–STING pathway, which also uses cyclic nucleotide secondary messengers to trigger cell death^40–42^. The membrane-remodelling proteins dynamin and ESCRT-III act in antiviral defence and the control of cell death in eukaryotes, and both have bacterial homologues that respond to phage infection. Indeed, the ESCRT-III homologue Vipp1, was first characterised in cyanobacteria^43–45^. Studying how bacterial cells trigger and coordinate cell death is therefore not only relevant to microbial ecology, but can also offer a lens into the origins of a process central to cell maintenance across all domains of life. The inherent multicellularity of filamentous cyanobacteria, which exist as dense biofilms, mats or blooms, plus their use of STAND, dynamin, and ESCRT III-like proteins make them an ideal system for studying links between programmed cell death, antiviral defense, and programmed cell death.

In this study, we explored a mechanism of cell death and lysis of an alkaliphilic mat-forming cyanobacteria, *Candidatus* “Sodalinema alkaliphilum” (previously named *Candidatus* “Phormidium alkaliphilum”), which has been domesticated from alkaline soda lakes in British Columbia, Canada. *Ca.* S. alkaliphilum grows in a consortium with its associated heterotrophs^46^, serving as a model microbial community maintained under high alkalinity and salinity. We inoculated this cyanobacterial consortium with natural threats from Good Enough soda lake^47^, resulting in a viral infection by a novel virus we refer to as *Sodalinema* virus “Sodapop” in this manuscript. Using serial filtration, metagenomics, metatranscriptomics and transmission electron microscopy we investigated the mechanisms by which an infection by Sodapop triggers programmed cell death in *Sodalinema*.

## Results

### Enrichment and propagation of an agent-of-death factor from natural soda lake community

A consortium of *Ca.* S. alkaliphilum and its associated heterotrophs was initially enriched from alkaline soda lake microbial mats, and displayed robustness against invasive microbes in previous large-scale growth trials ^4,5,48^. To further investigate this robustness, we mixed the domestic *Ca.* S. alkaliphilum consortium with freshly harvested microbial mats and lake water from the same alkaline soda lakes in an outdoor experiment lasting 21 days. Three conditions were tested: (1) domesticated *Ca.* S. alkaliphilum consortium alone, (2) microbial mats collected from Good Enough soda lake, and (3) an 80-20% (w/w) mixture of the domesticated consortium and the microbial mats. We used the ash-free dry weight (AFDW) to dry weight (DW) ratio as a measure for “biomass”, as these experiments contained microbial mats and salt precipitates which are challenging to quantify by conventional methods. Between days 16 and 21, a significant decline in biomass was observed in one of the mixed samples (Fig. 1A - purple lines and Fig. 1B). The supernatant from this sample was mixed with fresh domesticated *Ca.* S. alkaliphilum consortium to explore if this lysis was caused by a transferrable factor, resulting in the lysis of nearly all *Ca.* S. alkaliphilum cells after 4 days. This experiment was replicated 10 times, each time transferring only the lysate supernatant. Approximately 66 hours after addition of the supernatant, a rapid decrease in photosynthetic efficiency of the domesticated consortium was observed (Fig. 1C). In parallel, at 66 hours, the color of the consortium changed, and by 84 hours, no *Ca.* S. alkaliphilum cells were observed in the treated bottles (Fig. 1D). It appeared that the supernatants from the lysed cultures contained a factor causing cell death. We therefore first sought to identify this transferable factor.

**Figure 1.**
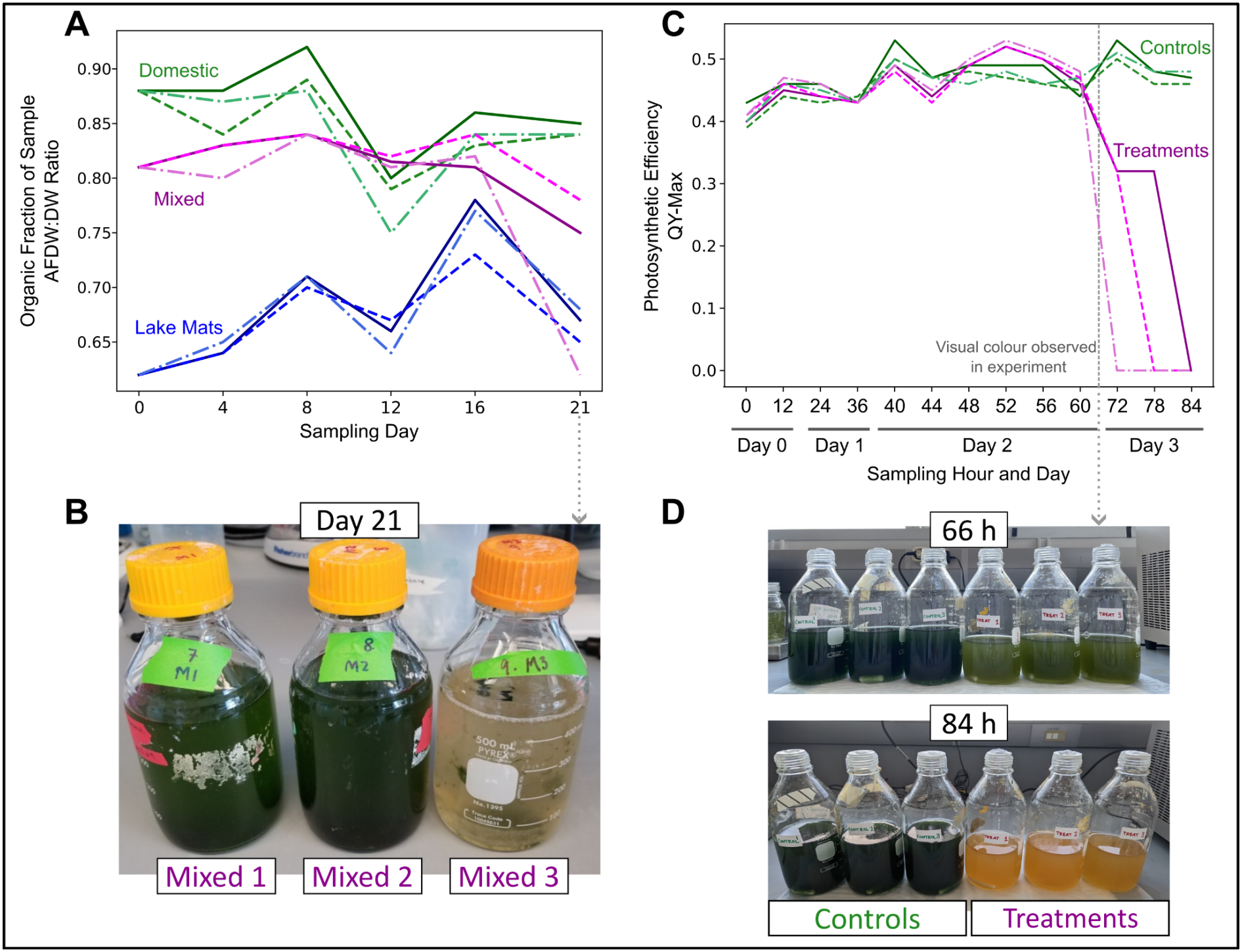
Enrichment of a transferrable agent causing reproducible lysis of Candidatus “Sodalinema alkaliphilum” cells: (A) Domesticated Ca. S. alkaliphilum incubated together with microbial mats freshly harvested from an alkaline soda lake. In one replicate (purple, dot-dash line), dry-weight organic content collapsed relative to other replicates (purple), domesticated-only (green), and lake-mats-only (blue) controls. (B) In this replicate (“Mixed 3”), cyanobacteria had all but disappeared at the end of the incubation. (C) Supernatant of this replicate induced reproducible collapse of domesticated Ca. “S. alkaliphilum” cultures, as visualized by the complete loss of photosystem quantum yield (QY-Max) relative to controls without addition of the supernatant. (D) Control and treatment bottles at 66-hours, where the first visual colour change was seen and at the end of experiment (84 h).

To determine the size of the factor responsible for cell lysis, the lysate supernatant was filtered through 100 kDa, 30 kDa, and 1 kDa filters. The *Ca.* S. alkaliphilum consortium incubated with 100 kDa filtered supernatants exhibited lysis, while complete lysis did not occur with 30kDa or 1 kDa-filtered supernatants. This suggested that a virus, protein, and/or a large metabolite may be the cause of the lysis.

### Metagenomic analyses reveal active viral infections during the lysis event

We first characterized community dynamics during lysis using metagenomic sequencing. Consistent with experimental observations, relative abundance of a MAG associated with *Ca.* S. alkaliphilum (bin 3) dropped sharply between days 0-4, while the relative abundance of heterotrophic community members increased concomitantly (Fig. 2A). The most abundant among these included a *Planctomycetota* (*Phycisphaerales*, Bin.5), multiple *Alphaproteobacteria* (*Oceanicaulis* sp., Bin.30 and *Glycocaulis* sp., Bin.36), a *Gammaproteobacteria* (*Wenzhouxiangella* sp., Bin.52), a *Bdellovibrionota* (Bin.10), and a *Bacteroidota* (*Cyclonatronum* sp., Bin.18), which have all been previously described as active and persistent members of the domesticated *Ca.* S. alkaliphilum consortium. Some of these heterotrophs were also detected in supernatant fractions; however, these bacteria are unlikely to have passed through a 100 kDa filter. Sequences from *Wenzhouxiangella* sp. (Bin.52) were also observed in “Day 9 Treatment Supernatant 0.22 filtered” samples. Given its confirmed role as a stable consortium member, these sequences most likely represent remnants from lysed *Wenzhouxiangella* cells resulting from an active viral infection (Fig. 2A-B).

**Figure 2.**
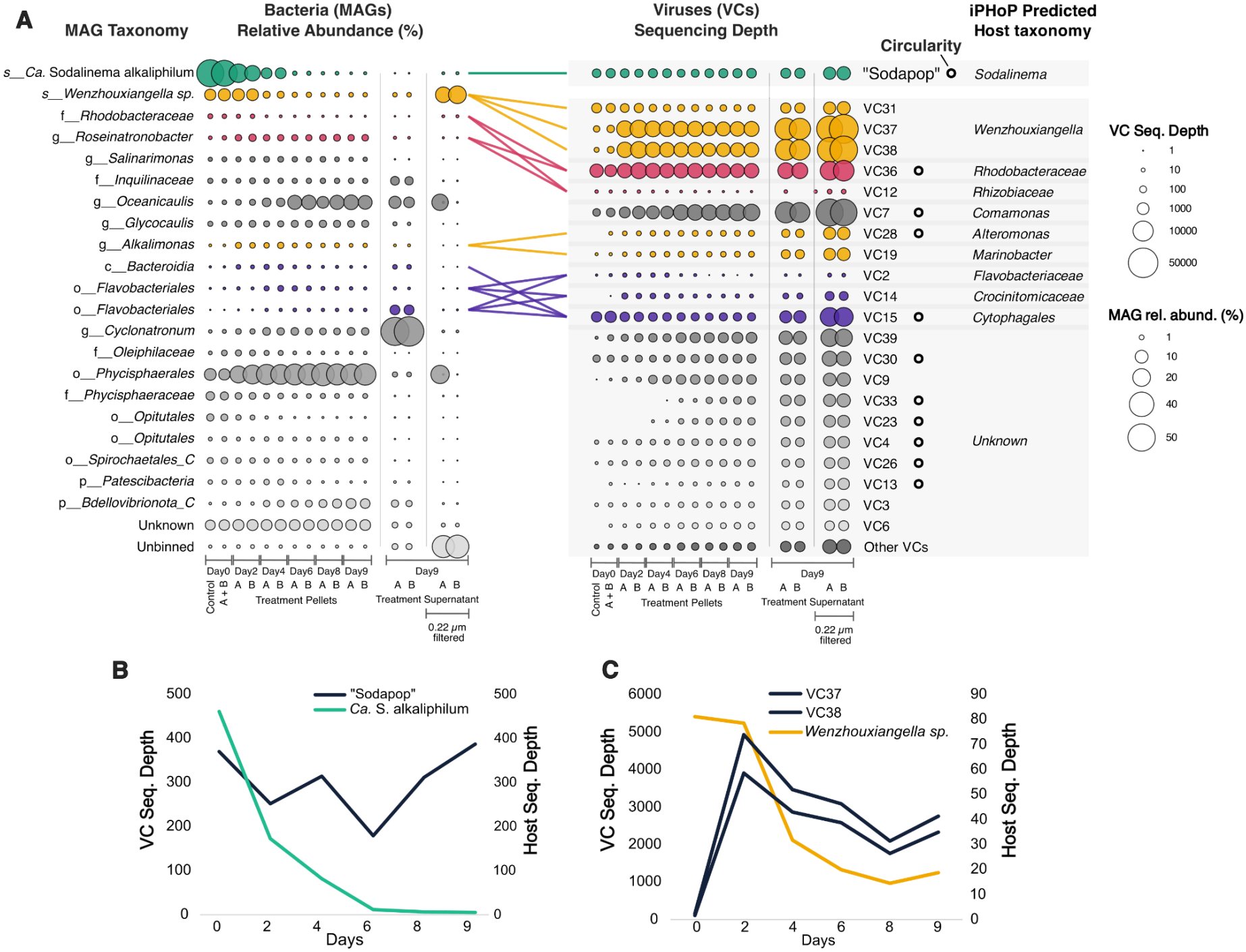
Viral dynamics in the cyanobacterial consortium. A) Trends in relative abundances of metagenome-assembled-genomes (MAGs) and viral contigs (VCs) during the incubation and in the (filtered) supernatant post-incubation. For day 9 samples, A and B refer to replicates. Lines between MAGs and VCs show the closest host prediction matches. Circular VCs are indicated with an unfilled circle and host predictions based on iPHoP are on the right. B) Sequencing depth profile comparisons for Sodalinema virus “Sodapop” with Ca. S. alkaliphilum. C) Sequencing depth profile comparisons for VC37/38 with Wenzhouxiangella sp.

Next, we assembled viral contigs (VCs) using MetaViralSPAdes from the 0.22 µm filtered samples. Forty viral genomes were identified by VirSorter2, comprising 23 circular and 17 linear contigs ranging from 3,000 (VC40) to 150,000 (VC1) base pairs. These viruses from the soda lake environment are evidently highly novel as comparisons to RefSeq Release 203 revealed that 36 of the 40 viral genomes shared less than 10% of their gene content with any known virus, and a BLASTn search against IMG/VR (v4.1) yielded no additional taxonomic or host insights for the four most abundant viruses. This novelty was further reflected in host prediction analyses using iPHoP^49^, which yielded high-confidence predictions for only 12 of the 40 VCs, all pointing to specific members of cyanobacterial consortium.

A single virus with a 150 kbp genome (“Sodapop”) was predicted with high confidence to infect *Ca.* S. alkaliphilum, based on four matching CRISPR spacers and a shared full-length gene. Using Pharokka, Phold, and Phynteny, we predicted 127 genes in the Sodapop genome, of which 50 received confident functional annotations^50–52^. A BLASTp^53^ search against the *Ca.* S. alkaliphilum genome identified a homologous gene, encoding an ATP-binding domain, with 98.5% sequence identity over 343 amino acids. Interesting features of the Sodapop genome included an integrase, suggesting that it is a temperate phage, and three DarB-like antirestriction genes (Fig. S1). Despite finding an integrase, we have never, in previous sequencing efforts and in this study, identified any prophages in the *Sodalinema* genome. The largest predicted gene in the viral Sodapop genome encoded a phage tail tape measure protein of ∼2,700 amino acids, indicative of an unusually long tail. Proteins annotated on the Sodapop genome are shown in Supplementary Figure S1.

The abundance of *Sodalinema* virus “Sodapop” remained relatively stable throughout the experiment, even though the host cells were lysing (Fig. 2B). In contrast, relative abundance of two other viral contigs (VC37, VC38) increased, coinciding with a decline in relative abundance of the inferred host of VC38, *Wenzhouxiangella*. Successful lytic infections could explain elevated sequencing depth of both these VCs in 0.22 µm-filtered supernatant samples taken on day 9 (Fig. 2A).

These data prompted us to investigate whether Sodapop infection might have triggered host antiviral defense and programmed cell death. Given that Sodapop was also observed in the control cultures at low relative abundance, we hypothesized that additional viral loading or the addition of a signalling molecule produced by the cyanobacteria in the treatment cultures could have triggered programmed cell death (PCD). This was also observed in a study by Watson et al., in which a high viral load caused a Type I-F CRISPR-Cas system to signal abortive infection, instead of adaptive immunity^54^. In the spatially-constrained natural environment of *Ca.* S. alkaliphilum, a microbial mat, viral load-induced PCD could be a sensible coordinated community-level response in which only the infected cells die, while in the continuously stirred laboratory culture, this signal could affect the entire population.

### Transcriptomics reveals an early CRISPR-Cas response to *Sodalinema* virus “Sodapop”

To distinguish lytic phage infection from a host-mediated abortive response, we next followed host and Sodapop transcription throughout the progression of cell death using time series metatranscriptomics. Metatranscriptomes from 44 samples collected between 0 and 96 hours were sequenced following inoculation with lysates from previously killed cultures. The mRNA reads were mapped to genomic features from the *Ca.* S. alkaliphilum genome, including protein coding genes, CRISPR arrays, non-coding RNA (ncRNA), transfer RNA (tRNA), transfer messenger RNA (tmRNA), repeat sequences, and retrotransposons. The 96h sample was excluded from further analyses due to a disproportionately high number of ribosomal RNA reads. We then calculated differential expression (DE) using DESeq2 in R^55^, comparing treatment samples to time-matched controls and to Day 0. Because cyanobacterial metabolism follows a circadian rhythm, daytime and nighttime treatment samples were compared to their respective daytime or nighttime controls (Fig. S2).

Transcript abundance (TPM) showed a decline in *Ca*. S. alkaliphilum reads beginning at 30–36 h, coinciding with a sharp increase in Sodapop transcripts. Sodapop transcripts subsequently declined between 60–66 h, followed by a continued decline in *Sodalinema* reads (Fig. 3A). Together with the stable Sodapop DNA sequences, this suggested that the virus Sodapop initiates transcription but fails to produce progeny, and that viral transcripts were degraded within the host cell prior to its demise, consistent with an abortive infection.

**Figure 3.**
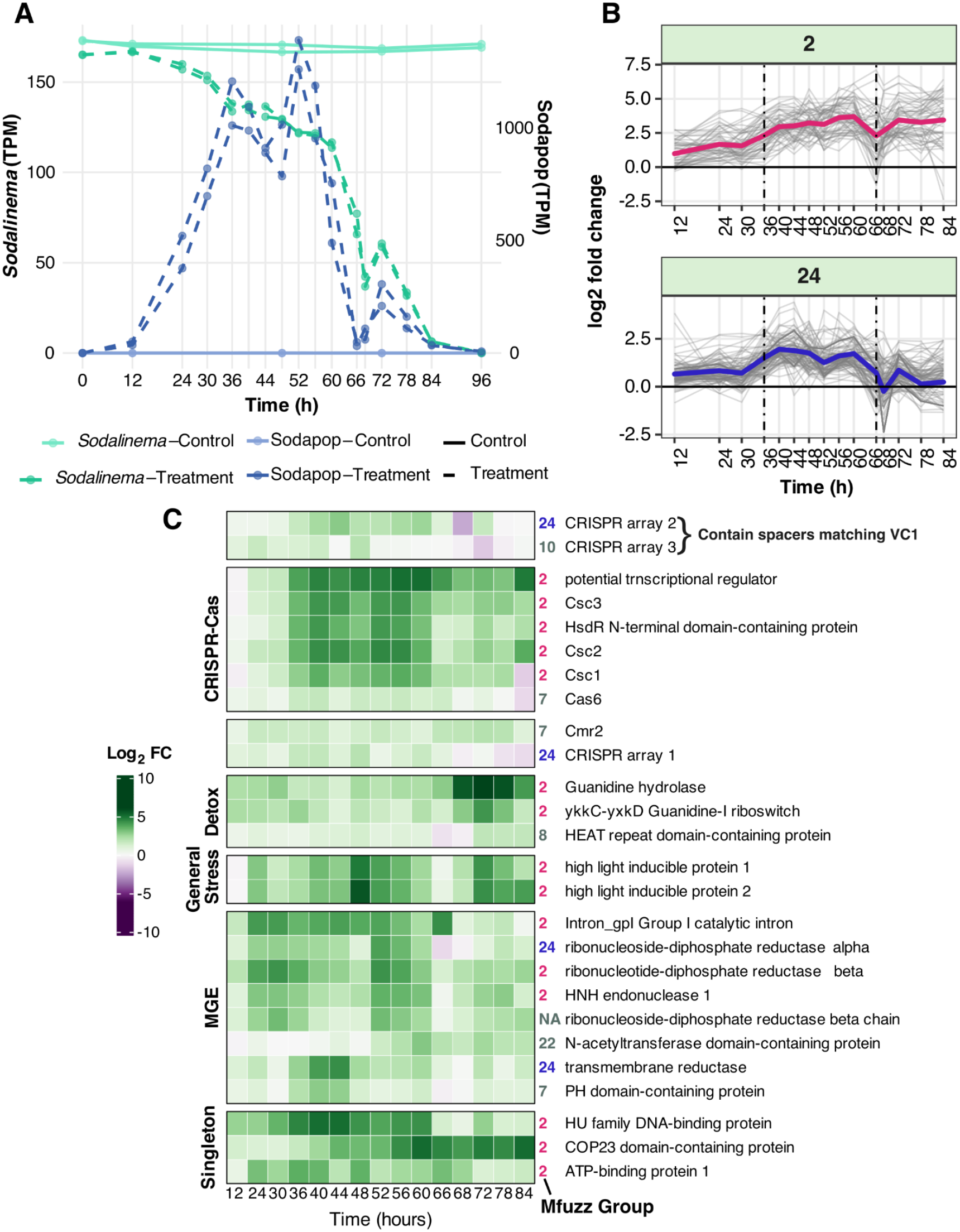
Transcript abundances and early-upregulated genes in the Ca. S. alkaliphilum genome. A) Trends in normalized read counts (in transcripts per million TPM) of the Ca. S. alkaliphilum and virus Sodapop (VC1) during the incubation (treatments versus controls). B) Early-upregulated genes are grouped by their coexpression profiles using the soft clustering algorithm Mfuzz. C) Heatmap showing differential expression (log2 fold change) of “early-upregulated” gene clusters. Each facet represents a cluster of genes adjacent to each other in the genome. CRISPR: Clustered Regularly Interspaced Palindromic Repeats; Cas: CRISPR-associated; Csc: CRISPR-associated subtype Clostridium; Cmr: CRISPR-associated RAMP module; MGE: Mobile Genetic Element.

To reconstruct the cascade of events, we clustered genes by expression profile across the 96 h time series using Mfuzz^56^ (Fig. S3). Groups 2, 7, and 24 contained genes significantly upregulated between 12 and 36 h (padj < 0.01, DESeq2), corresponding to the first cohort of differentially expressed genes (Fig. S4, Fig. S5). These early responses primarily indicated cellular stress prior to activation of any specific abortive infection mechanisms. For example, a guanidine-I riboswitch and adjacent guanidinase indicated a response to intracellular guanidine accumulation. Genes involved in ribosome modification, DNA organization, and nucleotide metabolism were also upregulated. An upregulated antibiotic biosynthesis monooxygenase located adjacent to a 16S rRNA methyltransferase indicated a need for rRNA protection^57^. Likewise, COP23, a gene responsible for regulating the circadian rhythm, was also progressively upregulated, reflecting a possible disruption of normal circadian regulation^58^. An HU-family DNA-binding protein indicated a response to degraded nucleic acids. Finally, a large early-upregulated gene cluster contained a Group I intron, ribonucleotide reductase subunits, an HNH homing endonuclease, and a putative tail tape-measure protein, resembling a domesticated mobile genetic element. Its sustained upregulation may reflect excision of this element or a stress-responsive regulatory function. Group I introns and homing endonucleases are widespread mobile genetic elements in both bacteria and phages^59^.

The strongest evidence linking this early response to phage infection came from induction of the Type I-D CRISPR-Cas system. The *Ca.* S. alkaliphilum genome encodes 7 CRISPR arrays and 5 Cas systems^60^, of which the type I-D system is characteristically widespread in cyanobacteria^61^. Six genes encoding the effector components of the Type 1-D system, including “CRISPR-associated, subtype-Clostridium” (Csc)1–3, “restriction enzyme subunit R (HsdR)”, and Cas6, were significantly upregulated from 24–30 h onward. Although this system lacked an adjacent CRISPR array, two arrays *in trans* were simultaneously upregulated, CRISPR array 2 and CRISPR array 3, which contained 1 and 3 spacers respectively, matching “Sodapop”.

In addition to the Type I-D cascade complex, a *cmr2* gene from a separate Type III-B CRISPR-Cas system was also upregulated early and throughout the time series. Cmr2 is a Cas10 homolog that can cleave foreign RNA and produce cyclic oligoadenylate (cOA) secondary messengers, which activate downstream antiviral effectors^62–64^. The remaining genes of the Type III system, however, were induced only later, suggesting that the complete system was only activated later. The early induction of stress responses, the Type I-D system and Sodapop-matching CRISPR spacers, and cmr2, together with the paired expression data strongly suggests the phage Sodapop triggered broad cellular stress and an antiviral immune response (Fig. 5A).

The transcriptional response changed markedly around 40–44 h, with the transition from an early potential antiviral response to preventing phage progeny via abortive infection. At this time, genes involved in photosynthesis, carbon-concentrating mechanisms, ribosome function, and ATP synthesis were strongly downregulated (Fig. S9, 5B), indicating a broad shutdown of core cellular processes. In parallel, multiple gene clusters associated with phage defense and cellular degradation became upregulated (Mfuzz groups 6, 16, and 22; Fig. 4A). We therefore interpreted 40–44 h as a major transition toward abortive infection, in which cellular resources were redirected from growth and maintenance toward restricting phage replication by dismantling the infected cell.

**Figure 4.**
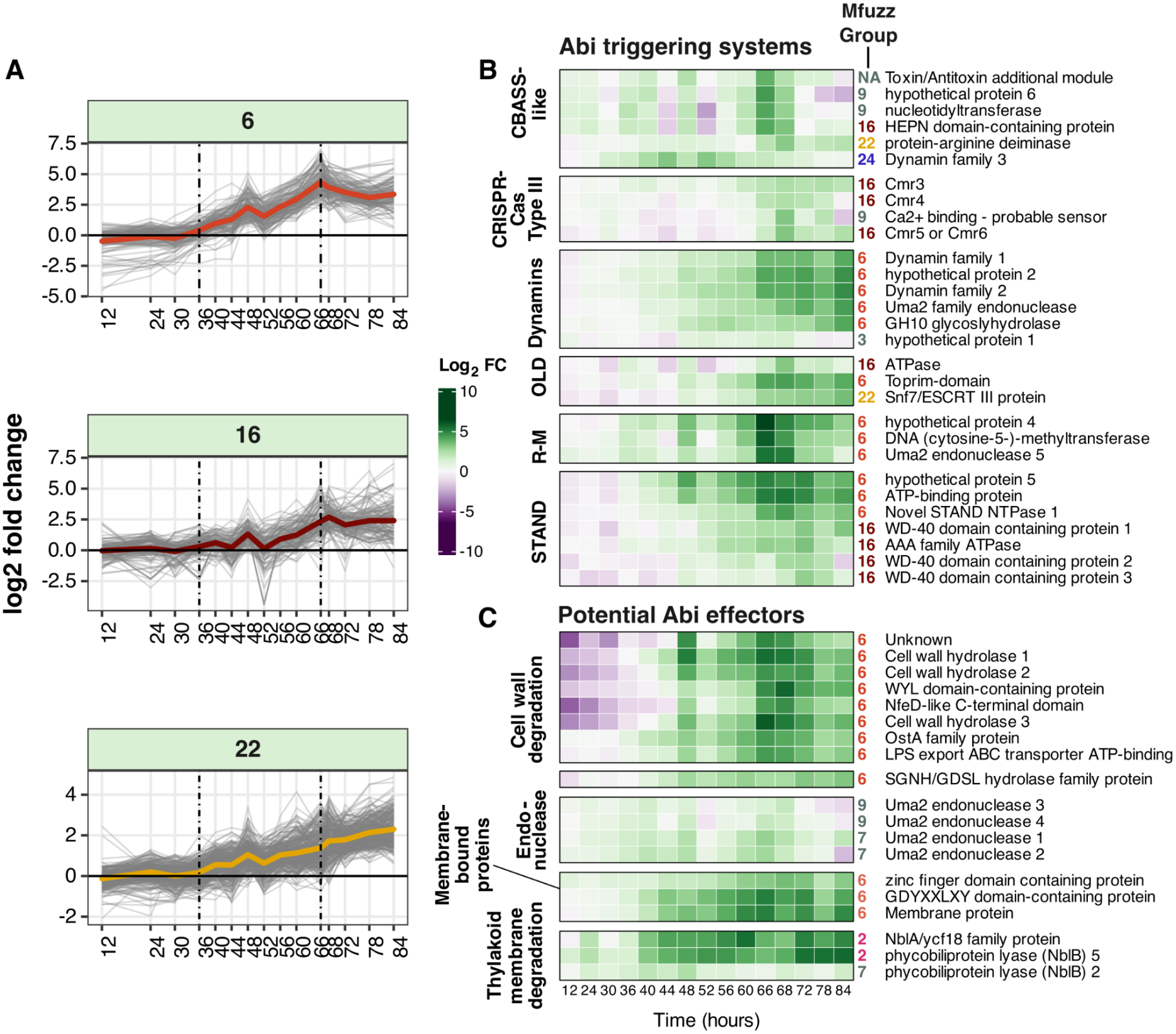
Mid-to-late upregulated gene clusters which correspond to either triggering or executing an abortive infection (Abi). A) Three main Mfuzz groups which represent the mid-to-late upregulated genes shown in B. B/C) Heatmap showing differential expression (log2 fold change) of “Mid-to-late upregulated” gene clusters (facets) which are related to triggering (B) and executing (C) cellular degradation. Each facet in panels B and C is a gene cluster with adjacent genes. Abi: Abortive infection, STAND: Signal Transduction ATPases with Numerous Domains, R-M: Restriction Modification, CBASS: Cyclic oligonucleotide-Based Anti-phage Signaling System, OLD: Overcoming Lysogenization Defect, CRISPR: Clustered Regularly Interspaced Palindromic Repeats; Cas: CRISPR-associated; Csc: CRISPR-associated subtype Clostridium; Cmr: CRISPR-associated RAMP module

**Figure 5.**
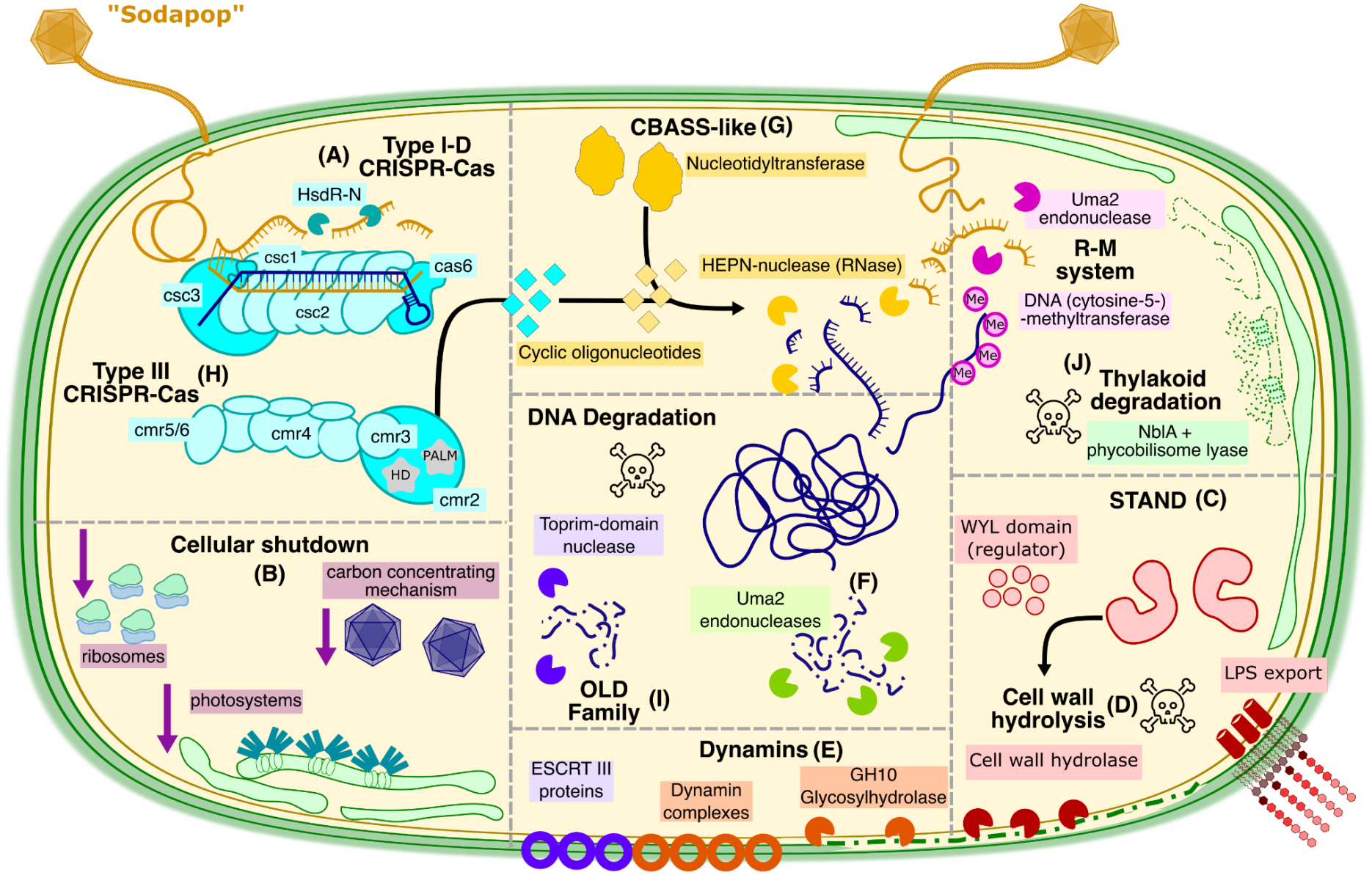
A schematic of the sequential and simultaneous programmed cell death processes occurring in Ca. Sodalinema alkaliphilum following a phage attack.

The temporal progression also raises the possibility that CRISPR-Cas activity contributed to transition toward abortive infection. Type I-D systems are thought to combine features of Type I and Type III systems^65^ and Type III systems have been linked to abortive infection through secondary messenger signalling^64,66–68^. A related Type I-F system has also been linked to abortive infection at high viral loads^54^. Thus, the CRISPR response may represent an early component of a broader antiviral network that ultimately converges on cell death. While it is unclear if all of these *Sodalinema* PCD strategies were mechanistically linked in the cells, their coexpression suggests that several complementary mechanisms were activated together.

### Multiple phage defense strategies are employed to trigger and coordinate programmed cell death

One response involved a putative antiviral signaling system centered around a STAND (Signal Transduction ATPases with Numerous Domains) NTPase. The seven-gene STAND cluster was upregulated from 44h onward (Fig. 4A). It was located adjacent to a significantly downregulated ATP synthase complex and contained hypothetical proteins, ATP-binding and ATPase proteins, and WD-40 repeat proteins. Structural prediction and reannotation with Foldseek^69^ identified one of the hypothetical proteins as a Novel STAND NTPase 1 domain-containing protein (Fig. 4B, 5B). STAND proteins are composed of a C-terminal signal recognition domain, an NTPase, and an N-terminal effector domain. They can contribute to phage-defense by recognizing phage-associated proteins and triggering abortive infection^70^. The 1,053-aa *Ca.* S. alkaliphilum protein contains an N-terminal sugar-binding domain, tetratricopeptide repeats, an ATPase domain, and a C-terminal WD-40 domain. STAND proteins are especially interesting because they play a role in the plant hypersensitive response, and occur in eukaryotes, including fungi and humans. Across all of these systems, they recognize a pathogen and drive cell death. Among Bacteria, they are prevalent in cyanobacteria and other phyla with multicellular lifestyles^37^. STAND proteins have a diverse range of effectors at their N-terminals, for example nucleases or caspases, which are implicated in executing the cell death. The transcriptomic data alone could not verify which potential effectors the STAND protein binds to via its N-terminal sugar-binding domain or the tetratricopeptide domains. One possibility is a connection between phage sensing and cell wall degradation, suggested by the co-expression of STAND with a gene cluster containing three putative cell-wall hydrolases, a WYL-domain protein, an NfeD C-terminal domain protein, and LPS transport proteins (Fig. 5D). WYL domains have also been associated with regulation of phage-defense systems, including abortive infection^71^.

From 48 hours onward, activation of a second potential abortive infection mechanism was observed; a five-gene cluster consisting of two dynamin genes, an Uma2 family endonuclease, a hypothetical protein, and a GH10 glycosylhydrolase (Fig. 5E). Bacterial dynamins, first discovered in cyanobacteria, are large GTPase structures that remodel cell membranes^45^. Dynamin-related proteins also exist in plant chloroplasts and more generally play a key role in endosymbiosis and organelle and cell division. In cyanobacteria, dynamin-like proteins are not involved in cell division; instead, they are hypothesized to function in stress responses by rebuilding and stabilizing the thylakoid membranes^72,73^. More recently, dynamins were shown to be involved in antiphage defense, where they delay cell lysis by accumulating at the cell membrane^74^. The dynamin gene cluster in *Ca*. S. alkaliphilum was localized near the Type I-D CRISPR system with four adjacent endonucleases (Fig. 5F), suggesting that they are all part of a broader defense island (Fig. 4A-B). Delayed lysis was evident in electron micrographs, which showed degradation of cell contents and thylakoid membranes prior to lysis (Fig. 6), and bacterial “ghosts” with near-intact cell envelopes after lysis (Fig. S2)^75^. Such an “inside-out” cell degradation has been previously observed in cyanobacteria^76^ and is known as “autophagic-like” cell death. Here, the endonuclease and GH10 glycosylhydrolase likely broke down genetic material and the peptidoglycan while cell lysis was delayed by the dynamin complexes (Fig. 6A). We hypothesize that keeping the cell envelope intact during the abortive infection allowed time for the cells to degrade “Sodapop” transcripts as well as other cellular components while preventing viral progeny from escaping.

**Figure 6.**
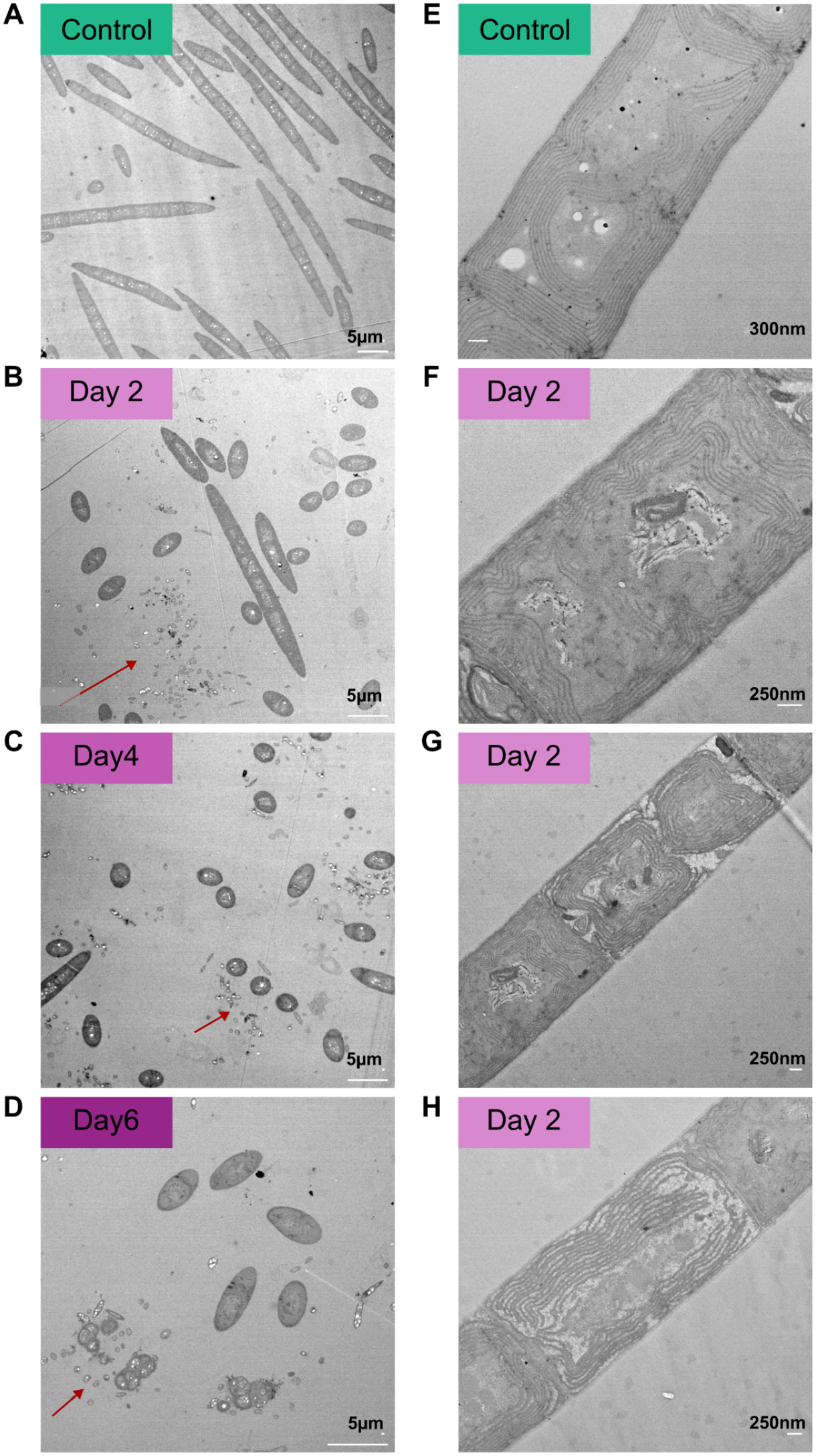
Transmission Electron Microscopy images of chemically-fixed and Epon-embedded cells taken at Day 0 (A), Day 2 (B), Day 4 (C), Day 6 (D). Red arrows show significantly more heterotrophic bacteria present in Day 2, Day 4 and Day 6 samples. Progression of cell degradation from Control and Day 2 samples shown in images (E-H), with a healthy cell shown in (E) and degrading cells shown in (F-H). Note: No viral particles were observed attached to or inside the cyanobacterial cells, and cell material and thylakoid membranes deteriorated prior to lysis. See Fig. S9 for more detailed images.

While investigating dynamin proteins in the *Sodalinema* genome, we discovered a third active abortive infection mechanism. This consisted of a gene cluster with a small protein from a toxin/antitoxin system, a hypothetical protein, a nucleotidyltransferase domain-containing protein, a HEPN domain-containing protein, a protein-arginine deiminase, and a second dynamin (Fig. 4A). The presence of a nucleotidyltransferase, which synthesizes cyclic oligonucleotide second-messengers, coexpressed with an adjacent HEPN domain-containing RNase effector suggested that this cluster encoded a cyclic oligonucleotide-based anti-phage signaling system (CBASS)^40^. In CBASS, synthesis of a cyclic oligonucleotide second-messenger activates a downstream effector protein (here, the RNase), which then degrades cellular RNA to arrest growth or kill the cell before phage replication can complete^40^ (Fig. 5G). CBASS is yet another antiphage defence system which shares its nucleotide-signaling-to-cell-death mechanism with the eukaryotic innate immune systems, specifically the cGAS-STING immune pathway^42^. Both systems can trigger cell death or dormancy^77,41,78^.

Although the expression of the CBASS-like gene cluster varied slightly across the time series, its sustained upregulation between 56 - 68h suggested that this cluster was active during the PCD and likely contributed by degrading RNA with the HEPN nuclease, the “RNase effector”. The CBASS-like cluster may also have cross-talked with the earlier-upregulated Cmr2. In Type III CRISPR-Cas systems, cyclic oligoadenylates (cOAs) produced by Cas10/Cmr2 typically activate CARF-HEPN effector proteins, most commonly Csx1 in Type III-B systems, or its homolog Csm6 in Type III-A systems (Fig. 5H). Since we did not observe upregulation of a Csm6/Csx1 homolog directly, it is possible that these cOAs instead activated the HEPN nuclease within the CBASS-like cluster. The co-expression of the CRISPR-Cas and CBASS supports this idea, because the remaining Cmr complex genes adjacent to *cmr2* were upregulated at 60h, coinciding with the sharp decline in “Sodapop” transcripts and the onset of extensive cellular degradation (Fig. 4B). CBASS and CRISPR-Cas systems, particularly Type III systems, have been hypothesized to work together through shared nucleotide signaling^62,40,79,41,68^.

A fourth gene cluster related to cellular degradation, containing an ATPase, a Toprim nuclease, and an adjacent Snf7/ESCRT-III-like protein, was upregulated from ∼48h onward (Fig. 4A). ATPase driven Toprim nucleases, known as the Overcoming Lysogenization Defect (OLD) family of proteins^80,81^ (Fig. 5I), are well-established antiphage defense proteins. They are also seen in phage defense systems such as Gabija and PARIS, in which the ATPase senses nucleotide depletion or other phage-induced cues and activates the Toprim domain as a nuclease effector, often triggering cell death^82–85^. Coexpression of the Toprim nuclease with the adjacent Snf7/ESCRT-III-like protein suggested that Snf7 protein is part of the same response. In cyanobacteria, Snf7/ESCRT-III homologs (Vipp1 and phage shock protein A (pspA) are involved in thylakoid membrane maintenance and acute stress-induced remodeling. They are evolutionarily related to the ESCRT-III machinery that performs membrane remodeling and vesicle formation, which contributes to antiviral defense in eukaryotes by blocking viral budding^43,44,81^.

A final gene cluster consisting of NblA and two phycobiliprotein lyases was upregulated from 40h onwards. Phycobiliprotein lyase, homologous to NblB, degrades phycobilisomes in response to environmental stress. NblA marks phycobiliproteins for degradation^86–88^. Thus, we propose that this gene cluster may be another membrane-associated effector module contributing to abortive infection (Fig. 5J). Its upregulation is consistent with the thylakoid membrane degradation observed in electron micrographs (Fig. 6H).

Together, these observations support a model in which *Ca.* S. alkaliphilum mounts a multi-pronged response to Sodapop infection, progressing from phage recognition to abortive infection by dismantling the cell. Early induction of the Type I-D CRISPR-Cas system, Sodapop-matching CRISPR arrays, and cmr2 indicates an initial attempt to restrict infection. This was followed by activation of multiple programmed cell death modules, including STAND, CBASS-like, dynamin-associated, ATPase–Toprim, and NblA-dependent pathways. Despite their distinct components, these systems share a common logic. First, they sense nucleotide depletion, DNA damage and presence of phage transcripts or proteins. Next, they activate effectors, ultimately leading to cell death. Several of these systems have striking parallels in eukaryotic immunity. STAND proteins are related to NLR-like pathogen sensors in plants^89^, CBASS uses second-messenger signaling homologous to cGAS–STING, and dynamin and ESCRT-III-like proteins mediate membrane-remodeling. We propose that these pathways act as a layered antiviral response, coordinating phage DNA cleavage, RNA degradation, and host metabolic shutdown, followed by cellular lysis.

### Transmission electron microscopy shows the progression of programmed cell death in *Ca.* S. alkaliphilum

We employed transmission electron microscopy (TEM) to visualise the process of cell death. Thin-sections of chemically-fixed and Epon-embedded cells were prepared for Controls, Day 2, Day 4, and Day 6 (Figs. 6A-D) for imaging. Additionally, supernatants from Control and Day 6 samples were concentrated and negatively stained with uranyl acetate to visualise remaining bacteria (Fig. S9-10) and potential phages (Fig. S11).

Intact “healthy” cyanobacterial cells and filaments were observed in the control samples (Fig. 6A, E, S9A). Supplementary figure S9A shows a cross section of a cell with the internal features labeled. Degrading *Ca.* S. alkaliphilum filaments, observed in the Day 2 sample (Fig. 6F-H), illustrated the cell death process. During this process, we observed deformation (Fig. 6F) and subsequent degradation (Fig. 6H) of the thylakoid membranes, without the presence of phages or phage-like particles inside the cell. These images supported the inside-out cell degradation suggested by our transcriptomic data. We also observed ghost cyanobacterial cells with partially intact cell envelopes and collapsed membrane stacks (Fig. S9B), consistent with the possibility that dynamins preserve the cytoplasmic membrane itself. Beyond preventing premature cell lysis, intact membranes may also have functioned as decoys for phages. Phages were seen attached to membrane fragments and outer membrane vesicles in TEM images (Fig. S11).

Despite a significant culture colour change during the lysis experiment, additional degraded *Sodalinema* cells were not observed on Day 6 compared to Day 2. This can be attributed to the nature of sample preparation for TEM, in which multiple centrifugation steps may have broken and removed partially degraded cells.

Heterotrophic bacteria were present but seldom observed in the Control sample (Fig. 6A, S10A), while treatments showed a relative increase in heterotrophic bacteria as the cyanobacterial cells lysed (Fig. 6B-D, S10B). Phage infections of heterotrophs were also observed (Fig. S10F-J).

Although we did not see any obvious phage infections of the *Sodalinema*, we observed a diverse array of viruses (phages) with distinct morphologies, and differing tail lengths and capsid sizes in the concentrated supernatants of lysed cultures. The most commonly observed phages were of siphovirus morphology with long tails. Based on the length of a tail length tape measure protein (∼2700 aa), we expected Sodapop to have a long tail (∼400nm at 0.15nm / amino acid^90^). Moreover, based on a genome size of 150 kbp, the expected T number was 13^91^ and an approximate capsid size of “Sodapop” was 80-90nm^92^ (calculations in the methods). Together these calculations suggested that the *Sodalinema* virus Sodapop is a temperate phage with a siphovirus morphology, approaching the jumbo phage territory for genome and particle size. We identified two candidates for “Sodapop” from viral particles fitting this description in the TEM images, but could not confidently assign a single one as “Sodapop” (Fig. S11C-D).

Many dying *Sodalinema* cells also displayed an accumulation of dark stained ∼40nm structures in between the thylakoid membranes. These dark structures could not be confidently annotated via TEM alone and are unlikely to be full sized phage capsids as they could not have accommodated the full 150 kbp genome. They could, however, be proheads, or spontaneous aggregates of major head proteins as major head proteins were upregulated in the transcriptome data between 52-60h (Fig. S11). Similar accumulation of dark particles have been seen in phage infections of cyanobacteria^93^. However, the ones noted in the referenced study are larger around ∼90nm.

Overall, TEM observations were consistent with the genomic and transcriptomic evidence that cyanobacterial lysis was not caused by a lytic Sodapop infection. Instead, the progressive degradation of cellular contents and thylakoid membranes prior to membrane collapse and lysis, together with the formation of bacterial ghosts, supported a controlled, inside-out cellular dismantling. These observations, combined with the coordinated induction of multiple antiphage and degradation pathways in the transcriptome, are consistent with a programmed cell death response that restricts phage replication while delaying cell lysis.

## Conclusion

By scouting for natural threats to *Ca.* Sodalinema alkaliphilum in Goodenough Lake, we discovered a large novel cyanophage “Sodapop” which triggers programmed cell death in domesticated *Ca.* S. alkaliphilum. Sodapop was observed to be transcriptionally active but did not increase in genomic abundance and no evidence of lytic infection was observed. Instead, *Ca*. S alkaliphilum mounted an early CRISPR-Cas response to fight off the infection followed by cellular dismantling using STAND, CRISPR-Cas Type III, CBASS-like, dynamin-associated, ATPase–Toprim, and NblA-dependent pathways, resulting in abortive infection. This programmed cell death response was comprehensive, and included RNA/DNA degradation, metabolic shutdown, and membrane remodeling and degradation. TEM observations supported this model, showing progressive degradation of cellular contents and thylakoid membranes inside out before lysis and the persistence of partially intact bacterial “ghosts”, which may have acted as decoys for free phages. Several of the identified defense components have functional or evolutionary counterparts in eukaryotic innate immunity and programmed cell death, including NLR-like STAND sensors, cGAS–STING-like second-messenger signaling, and conserved dynamin- and ESCRT-related membrane-remodeling machinery. Together, our findings suggest that *Ca.* S. alkaliphilum responds to phage infection through overlapping antiviral pathways that converge on abortive infection and controlled cellular dismantling, highlighting programmed cell death as an vital and evolutionarily conserved outcome of cyanophage–host interactions in natural environments.

## Methods

### Sample collection, experimental setup and sample processing

#### Sample collection from Good Enough soda lake

Lake water and microbial mats were collected from Good Enough Soda Lake, British Columbia, Canada in large 20L totes. An additional 60 L of lake water was filtered through a nylon net followed by a 25 µm screen at the field site. All samples were transported to Calgary, Canada 24 hours later and stored in a 4°C fridge.

### Experimental setup and propagation

#### Growth media

Growth media for all experiments described below was made using MilliQ water (SigmaAldrich, USA) by adding Na_2_CO_3_ (210 mM), NaHCO_3_ (78 mM), K_2_HPO_4_ (1.4 mM), NaNO_3_ (4.0 mM) MgSO_4_·7H_2_O (1.0 mM), CaCl_2_·2H_2_O (0.2 mM), KCl (6.0 mM), NaCl (0.4 mM), 1 mL L-1 of trace metal solution and ferric ammonium citrate at 10 mg L-1. This growth medium is pH 10^5^.

#### Initial mixing experiment

This experimental setup describes how microbial mats and lake water from an alkaline soda lake were mixed with a domestic cyanobacterial consortium enriched *Ca.* S. alkaliphilum. The domestic cyanobacterial consortium consists of a single cyanobacterium *Ca.* S. alkaliphilum (∼80% community abundance) and heterotrophic bacteria (20% community abundance)^46^. It was initially sourced from alkaline soda lakes from the Cariboo Plateau in British Columbia, Canada in 2014 and has since been maintained in the laboratory in the high pH, high alkalinity media as described above4,49.

Nine 2 L plastic containers, wrapped with red cellophane were set up outdoors in June 2021 in Calgary, Canada. Containers were inoculated with domestic cyanobacterial consortium cultures (henceforth referred to as “domestic”), fresh microbial mats sourced from Good Enough soda lake (henceforth referred to as “lake mats”), and a mixture of the domestic cultures and microbial mats in a 80:20 by weight ratio (henceforth referred to as “mixed”), in triplicates. Each inoculation was made in the growth medium described above, with a target wet-weight density of 4g/L, except “mixed” cultures, which had 20% (v/v) lake water. Samples were taken every 4 days for 21 days, of which 100 mL were used for density measurements and 200 mL were centrifuged at 4500 rpm for 25 minutes and pellets stored at -80°C. New media was added after sampling to restore each container to a target wet-weight density of 4g/L. Ash-free dry weight densities were measured using the same protocol as described by Haines et al^5^.

After 21 days, two out of three “mixed” cultures had significantly lower densities than the “domestic” and “lake mats” inoculations. On Day 21, supernatants from these “mixed” cultures were filtered through a 0.22 µm bottle filter and the resulting filtrates were used to inoculate fresh domestic cultures in the laboratory to propagate the cyanobacterial cell lysis.

#### Propagation of cell lysis

After the initial propagation described in the “Initial Mixing Experiment”, lysates from previously inoculated cyanobacterial consortium cultures were used to inoculate fresh cyanobacterial consortium cultures in 50% growth medium by volume. Lysates were first centrifuged at 4500 rpm for 15 minutes, and then supernatants were transferred to fresh cyanobacterial consortium cultures.

### Experimental setup for metagenomics, transmission electron microscopy (TEM) and metatranscriptomics

Domestic cyanobacterial consortium cultures (as described in the “Initial mixing experiment”) were used for experiments from which samples were collected for metagenomics, transmission electron microscopy and metatranscriptomics. Each experiment was set up three times, once in 2021 for metagenomics, 2022 in the Netherlands for transmission electron microscopy (TEM) and in 2023 for metatranscriptomics.

Controls and treatment bottles, containing “domestic” cultures and fresh growth media in equal amounts, were set up in duplicates under full spectrum artificial lights at an intensity of 20 µmol photon m−2 day−1. Control bottles only contained “domestic” cultures and fresh media. Supernatants from previously lysed “domestic” cultures were filtered through a 0.2 µm PES membrane bottle-top vacuum filter (514-0340, VWR, USA) and the resulting filtrates were used to inoculate the treatment bottles at 15% by volume (i.e. treatment bottles containing 50 mL of “domestic” cultures, contained 50 mL of media and 15 mL of previously lysed cell inoculant).

For metagenomics, the experiment described above was run for 9 days, during which, fresh media was added on Day 4 to replace 50% of the cultures. For TEM, the experiment described above was replicated at Radboud University, Netherlands and was run for 6 days. Inoculations of “domestic” cultures were staggered so that Day 0, 2, 4 and 6 samples could be collected on the same day. For metatranscriptomics, the experiment described above was run for 4 days, during which, fresh media was added each day to replace 10% of the sampled culture as a more intensive sampling protocol depleted the cultures faster.

#### Experimental setup for serial filtration

Controls and treatment bottles, containing “domestic” cultures and fresh growth media in equal amounts, were set up in triplicates under full spectrum artificial lights at an intensity of 20 µmol photon m−2 day−1. Control bottles only contained “domestic” cultures and fresh media. Supernatants from previously lysed cultures were filtered serially first through a Corning® Spin-X® UF 100K MWCO (CLS431491, SigmaAldrich, USA) at 2500 RCF for 25 minutes, then through a Corning® Spin-X® UF 30K MWCO (CLS431489, SigmaAldrich, USA) at 2500 RCF for 15 minutes and finally through a 1 kDa Pall® Microsep® Advance Centrifugal Devices with an Omega Membrane (MCP001C41, Cytiva, USA) at 5000 RCF for 15 minutes. Fresh cultures were inoculated with filtrates from each filtration step at 15% ratio by volume.

#### Metagenomics sample preparation

During sample collection for metagenomics, 50 mL of from each treatment bottle was collected every 2 days and centrifuged at 4500 RPM for 15 minutes. The resulting biomass pellet was transferred to a new tube. The resulting supernatant was concentrated by centrifuging using Centricon Plus-70 10-kDa Centrifugal Filters (MilliporeSigma) at 3000 RCF for at least 25 minutes. The concentrated supernatant was combined with the biomass pellet and stored at -80℃.

On Day 9, an extra 100 ml was sampled from each treatment bottle and centrifuged at 4500 RPM for 15 minutes. From the supernatant, 50 ml was concentrated using Centricon Plus-70 10-kDa Centrifugal Filters (MilliporeSigma) and the remaining 50 ml of supernatant was passed through a 0.2 µm PES membrane bottle-top vacuum filter (514-0340, VWR, USA) and the filtrate concentrated using Centricon Plus-70 10-kDa Centrifugal Filters (MilliporeSigma). These samples represent the “Day 9 Treatment Supernatant” and “Day 9 Treatment Supernatant 0.22 filt” samples in the metagenomics results, respectively.

DNA was extracted from all samples using the MpBio FastDNA™ SPIN Kit for Soil (MP Biomedicals) and 500uL of biomass. NEBNext Ultra II DNA Library Prep Kit (New England Biolabs) was used to prepare libraries. Libraries were sequenced on the Illumina NovaSeq 6000 at 300 base-pair cycles and producing 40 million paired-end reads per sample.

#### TEM Sample preparation

For TEM sample preparation, samples were collected from the Control, Day 2, Day 4 and Day 6 bottles and concentrated on a 0.45 µm cellulose-acetate filter. The resulting biomass on the filters was then chemically fixed using a fixative consisting of 2% paraformaldehyde and 0.5% glutaraldehyde in 0.1M PHEM buffer at pH 6.9 for 1 hour.

Post-fixation was carried out using 2% osmium tetroxide supplemented with 1.5% potassium ferricyanide in 0.1M PHEM buffer at pH 6.9 for 1.5 hours on ice. Subsequently, the samples were washed with ultrapure water, dehydrated using a graded acetone series, and stepwise infiltrated and embedded into Epon resin. Embedded samples were sectioned using a Reichert-Jung Ultracut E Ultramicrotome (Leica Biosystems, Canada) into sections of 65nm thickness and stained with uranyl acetate and lead citrate. Stained thin-sections were imaged using a JEOL 1400-flash TEM, operating at 120kV (JEOL, Japan).6

Additional supernatant samples were taken from the Control and Day 6 bottles and spun down at 10000 RCF for 10 minutes, applied to a grid, blotted and negatively stained with 0.5% uranyl acetate for 1 minute. Negatively stained samples were imaged using a JEOL 1400-flash TEM, operating at 120kV (JEOL, Japan).

#### Calculation of *Sodalinema* virus Sodapop particle size

The tail length for Sodapop was estimated from the length of the tail tape measure protein (∼2700 amino acids), multiplied by a constant of 0.15 nm/amino acid^90^, resulting in an estimated tail length of ∼400 nm.

The capsid T-number of T=13 was estimated using a linear correlation between capsid architecture and genome length, as described by Lee et al.^91^

To approximate capsid size, the capsid volume was first calculated using a correlation between capsid volume and genome length for dsDNA phages, yielding a volume of ∼3×10⁵ nm³^92^. The internal radius was then back-calculated using the sphere volume formula (V = 4/3πr³). The external radius was obtained by adding a 2 nm wall thickness to the internal radius, giving an external radius of 40–45 nm and, correspondingly, an outer diameter of 80–90 nm.

#### Sample processing for metatranscriptomics and fluorometric measurements

During sample collection for metatranscriptomics, 50 mL of from each treatment bottle was collected every 4-12 hours and centrifuged at 4500 RPM for 15 minutes. The supernatant was discarded.

For fluorometric measurements, technical triplicate samples of 1 mL were collected from each bottle into a 96-well plate. Efficiencies of photosystem I and II were measured via maximum quantum yield (QY-max) using a Closed FluorCam FC 800-C and the FluorCam7 software (Photon Systems Instruments, Czech Republic).

RNA was extracted from the fresh biomass pellet using Qiagen RNeasy PowerSoil Total RNA Kit using the standard kit protocol. The protocol was modified at Step 9, where samples were incubated at -20℃, for up to 8 hours to pool samples for RNA extraction. Nine samples (AT1, DT2, HC1, HC2, XT1, MT1, NT1, OT1 and OT2) were also treated with DNase using the Invitrogen DNAse Kit (New England BioLabs, ref). cDNA libraries were prepared using NEBNext Ultra II Directional RNA Library Prep Kit (New England Biolabs), which included an rRNA depletion. cDNA libraries were then sequenced on the Illumina NextGen 500 sequencer.

### Computational methods

#### Commands and options used for each program or script mentioned in the Methods are listed in Supplementary Methods 1

##### Assembly and binning of metagenome-assembled-genomes (MAGs)

Paired-end reads from 18 samples (Supplementary Table 1) were processed using bbduk^94^ to trim adapters, contaminates, low complexity regions and low quality ends. Quality controlled reads from all 18 samples were co-assembled using MegaHit^95^ into a single assembly, henceforth referred to as “co-assembly”. MetaQuast v5.21^96^ was used to assess assembly quality and statistics. Reads from all samples were mapped onto the co-assembly using bbmap, with the ambiguous reads discarded and a minimum percent identification of 95%. Sequencing depth for all contigs from the coassembly was then calculated using the “jgi_summarize_bam_contig_depths” script as part of the MetaBat2^97^ workflow. Contigs from the coassembly were binned using MetaBat2 into 102 MAGs. MAG completeness and contamination was assessed with CheckM2 v1 ^98^. Seventy MAGs, with a completeness >70% and contamination < 5%, and the unbinned contigs were retained for downstream analyses. Taxonomy was assigned to the MAGs using the Genome Taxonomy Database (GTDB R98) and the GTDB-toolkit v1.5^99,100^. Coverage and relative abundance for the retained MAGs was estimated from mapping results using CoverM v0.6.1^101^. Finally, MAGs were annotated using MetaErg v2.3.36^102^.

##### CRISPR-Cas analysis

For each individual sample, reads were assembled using MegaHit for identifying CRISPR arrays, which might change between samples. MAGs representing *Ca.* S. alkaliphilum were extracted from these assemblies by mapping contigs onto the *Ca.* S. alkaliphilum MAG from the co-assembly using MetaQuast. CRISPR arrays were identified in all the sample-specific *Ca.* S. alkaliphilum MAGs using minced v0.4.2^103^.

##### Viral metagenomics

Reads from samples S64, S65, S66, S70, corresponding to “Day 9 Treatment Supernatant” and “Day 9 Treatment Supernatant 0.22 filt” samples (For sample descriptions, refer to the “Sample Processing for Metagenomics” section), were re-assembled using MetaViralSpades^104^ to specifically assemble viral genomes (referred to as “viral assembly”, Supplementary Table 1). Contigs from the initial co-assembly and the new viral assembly were processed through VirSorter2^105^ as described in the VirSorter2 protocol^106^, and deduplicated using BLASTn^53^. This resulted in 40 provisional viral genomes. Reads from all samples were then mapped back to the viral genomes and MAGs using bbmap, to estimate their relative sequence abundances.

The 40 provisional viral genomes identified in this study were compared to reference viral genomes (RefSeq Release 203) using a (1 - Dice coefficient)^107,108^ and visualised using Cytoscape v3.9.1^109^ to determine viral taxonomy. Host were predicted for the viral genomes using iPHoP^49^, which finds the consensus of multiple prediction methods including BLASTn to reference genomes in the Genome Taxonomy Database, BLASTn to custom CRISPR spacer database^53,100^, RaFAH^110^, WIsH^111^, VirHostMatcher (VHM)^112^, and Prokaryotic virus Host Predictor (PHP)^113^. Predicted hosts were manually validated for each virus based on the taxonomy of the available MAGs from this study. Additionally, sequencing depth profiles were compared for viral genomes with the highest abundances as well as those predicted to infect high abundance bacterial community members to explore potential viral dynamics during the lysis experiment.

#### Metatranscriptome analysis

*R* scripts used differential expression analysis and soft clustering of genes can be found in this GitHub repository: https://github.com/vmkhot/Metatranscriptomics/tree/main/R-scripts

Paired-end reads from 44 RNA sequencing libraries were quality controlled by trimming all reads to 50bp, filtering for reads with a quality score above 15 using bbduk, and removing remaining rRNA sequences using SortMeRNA^114^. Reads were mapped to predicted genes and genomic features (including CRISPR arrays, non-coding RNA, transfer RNA, transfer messenger RNA, repeat sequences, and retrotransposons) of *Ca.* S. alkaliphilum genome^115^, as well as all other MAGs, 40 viral genomes and unbinned sequences from the metagenomic co-assembly (For the co-assembly, refer to section “Assembly and binning of metagenome-assembled-genomes (MAGs)”) using the “seal.sh” script from BBTools^94^.

Raw counts of genomic features from all MAGs (including *Ca.* S. alkaliphilum genome), viral genomes and unbinned sequences with > 250 mapped reads in any given sample were used to assess the quality of raw counts data and groupings of the samples. These raw counts (representing 15,377 genomic features) were processed using the *DESeq2* pipeline in R^55^ using default settings (Fig. S2). Based on these results and the high rRNA contamination in hour-96 libraries, only raw counts from samples at hour 0 to hour 84 were used for further analysis.

Reads mapped to the *Ca.* S. alkaliphilum from 0 h to 84 h samples were extracted from the mapping results and were used as raw counts per genomic feature. Control samples taken at the same time as treatment samples were used to calculate differential expression for each time point. The *DESeq2* pipeline was used to calculate the differential expression, and therefore the log2 fold changes, of each genomic feature using an interaction design of “condition + hours + condition:hours”, where “condition” represents either control or treatment samples and “hours’’ represents the time point at which samples were taken. Results from DESeq2 were queried for each time point and filtered for log2 fold changes greater than 0.5 (or less than-0.5) using the “lfcShrink” function and plotted using the “plotMA’’ function (Fig. S3). Genomic features with log2 fold changes with a s-value less than 0.005 (“alpha=0.005”) in 3 or more samples were considered significant. The s-value represents a probability that the log2 fold change for a tested genomic feature is false (false discovery rate)^116^.

#### Clustering genes based on coexpression over the time-series

All genomic features with transcripts mapped to them were clustered using the *Mfuzz* package in R^56^, which implements a c-means soft clustering algorithm. The fuzzifier “m” was chosen using the “*mestimate*” function and the optimal number of clusters were chosen using the “*Dmin*” function. Mfuzz assigns a “membership score” between 0 and 1 to each gene, reflecting the similarity of the gene expression profile to the general profile of the cluster. A score of 0 indicates that the gene’s expression profile does not align with this cluster, while a score of 1 indicates a perfect match. Genes can belong to more than one cluster, following a soft clustering approach. However, to minimise cluster overlaps and select for genomic features with distinct patterns, genomic features with membership scores < 0.7 were discarded from each cluster.

## Author Contributions

V.M.K. designed and conducted the initial study, sampling and experiments, analysed data and wrote the manuscript. M.H. designed and conducted the initial study, sampling and experiments. R.M. conducted the TEM analyses. R.S. helped with additional experiments. L.v.N. supervised the TEM analyses. M.S. supervised the entire study and provided feedback on the manuscript.

## Acknowledgements

The authors would like to acknowledge the support from Janine McCalder and Maria Bautista Chavarriaga for their support with virus-related lab work and RNA sequencing and Lianchun Yi for her support with RNA isolation.

## AI Statement

The AI agents Claude v5.5 by Anthropic and ChatGPT v4 and v4.5 were used in this study to make programming scripts for data analysis and editing the manuscript text for readability.

## Data Availability

All raw reads used for metagenomic and metatranscriptomic analyses are available under project PRJEB131354 in the European Nucleotide Archive (ENA). Individual sample accessions can be found in Supplementary Table 1. Analysis code for metatranscriptomic and clustering analyses can be found here: https://github.com/vmkhot/Metatranscriptomics/tree/main

