## Supplementary Information for "Phage infection triggers multi-pronged abortive infection in filamentous cyanobacterium *Ca.* “Sodalinema alkaliphilum”"

### Supplementary Tables

Supplementary Table 1. Information about datasets used for metagenome and metatranscriptome analyses

Supplementary Table 2. Information on Metagenome-Assembled-Genomes (MAGs) including bin quality as reported by CheckM2[1], Genome Taxonomy Database taxonomic classifications, sequencing depth and relative abundance

Supplementary Table 3. Information on viral contigs including viral taxonomy, host predictions, annotations as reported by, Pharokka, Phold, Phynteny[3–5] and sequencing depth.

Supplementary Table 4. Genomic features, annotations, assigned Mfuzz groups and log2 fold changes for *Ca. S. alkaliphilum*.

### Supplementary Methods

Supplementary Methods 1. Commands and scripts used for computational analyses used in the study. Also available at http://github.com/vmkhot/useful-scripts/blob/main/Commands_used_methods_VK.md

### Supplementary Figures

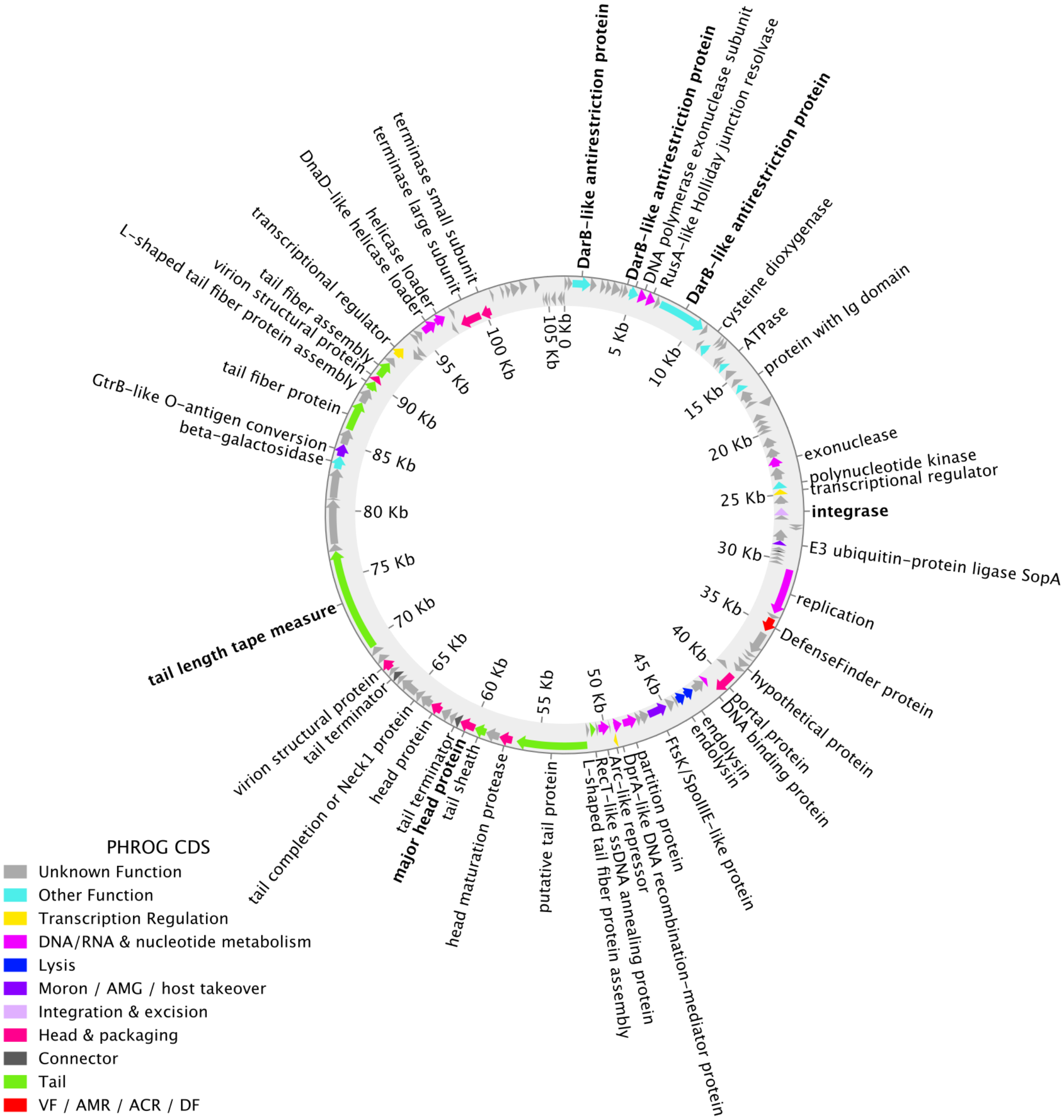


***Supplementary Figure S1:*** *Genes annotated on the Sodalinema virus “Sodapop” genome by Pharokka and Phold3,4. Proteins in bold are discussed in the main text.*

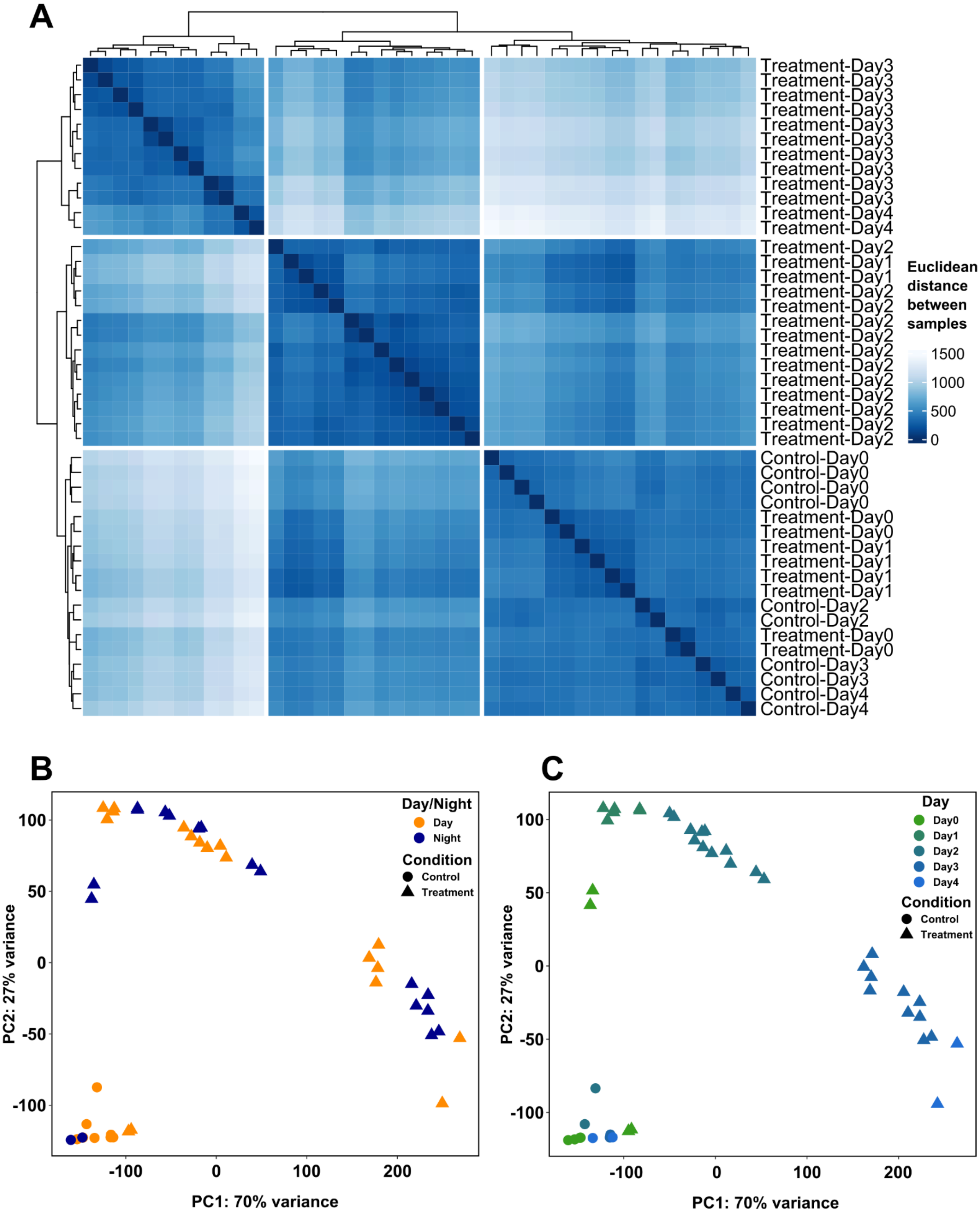


***Supplementary Figure S2.*** *Clustering of samples based on genomic features from the entire metagenomic assembly with at least 250 mapped reads in any given sample using euclidean distances (A), and PCA plots (B and C). (B) shows sample distribution by daytime versus nighttime and (C) shows sample distribution by day. Control samples from each day cluster together.*

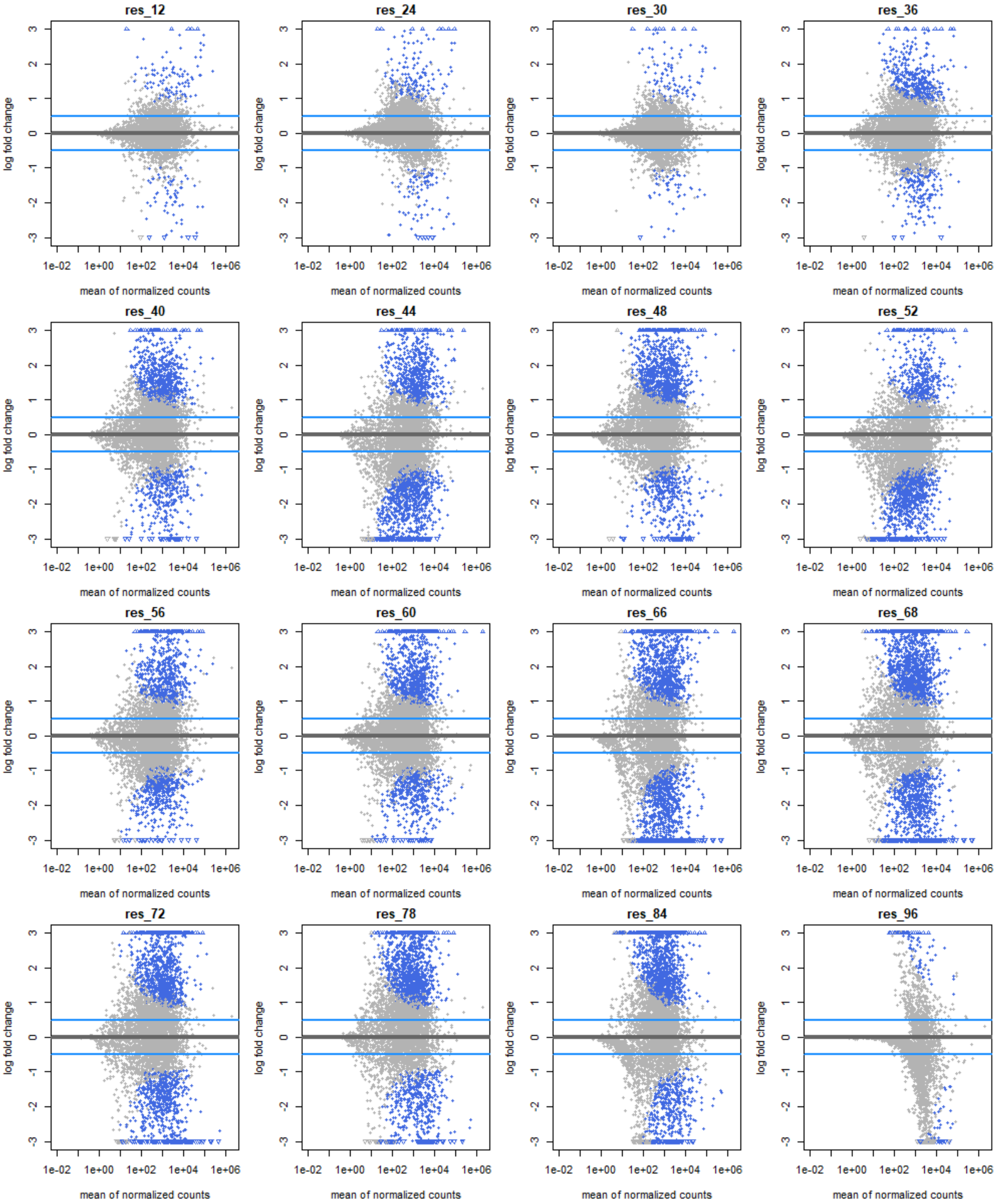


***Supplementary Figure S3.*** *Differentially expressed genes in the* Ca. *S. alkaliphilum at different sampling time points (blue dots). Blue lines represent threshold values for log2 fold changes of 0.5 (and -0.5). Only genes with a false discovery rate < 0.005 are coloured.*

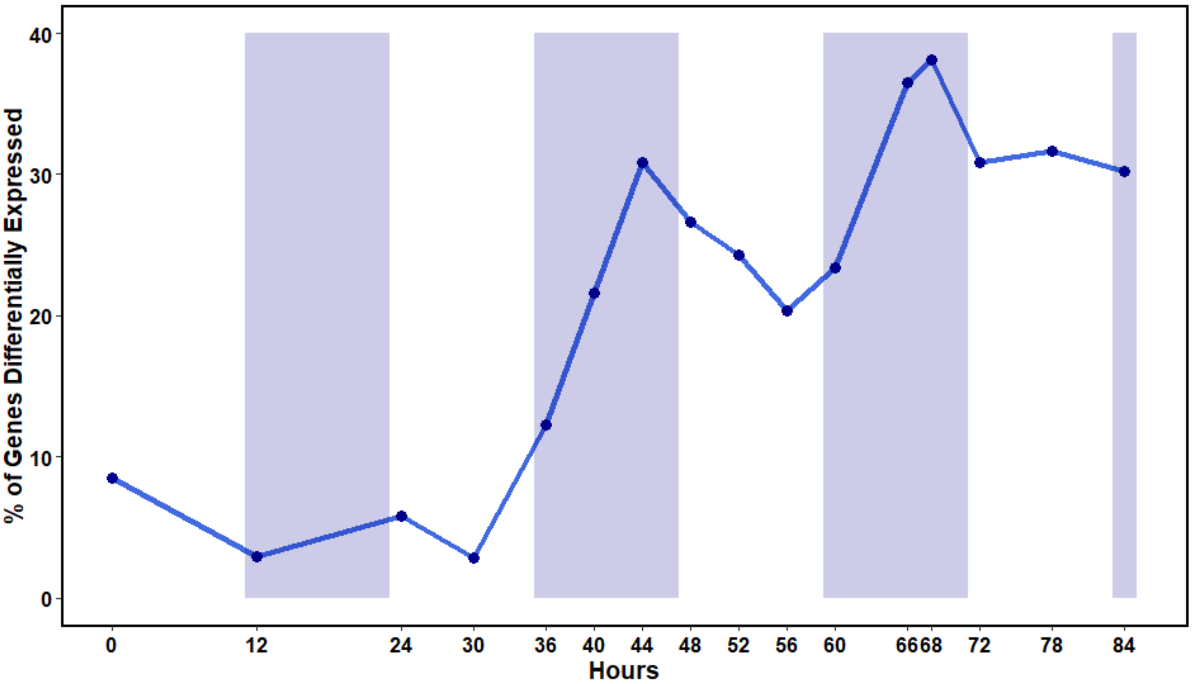


***Supplementary Figure 4.*** *Percent of significant differentially expressed genes from* Ca. *S. alkaliphilum in each time point. This reflects the same data as Fig. S3. Shaded areas are night time samples.*

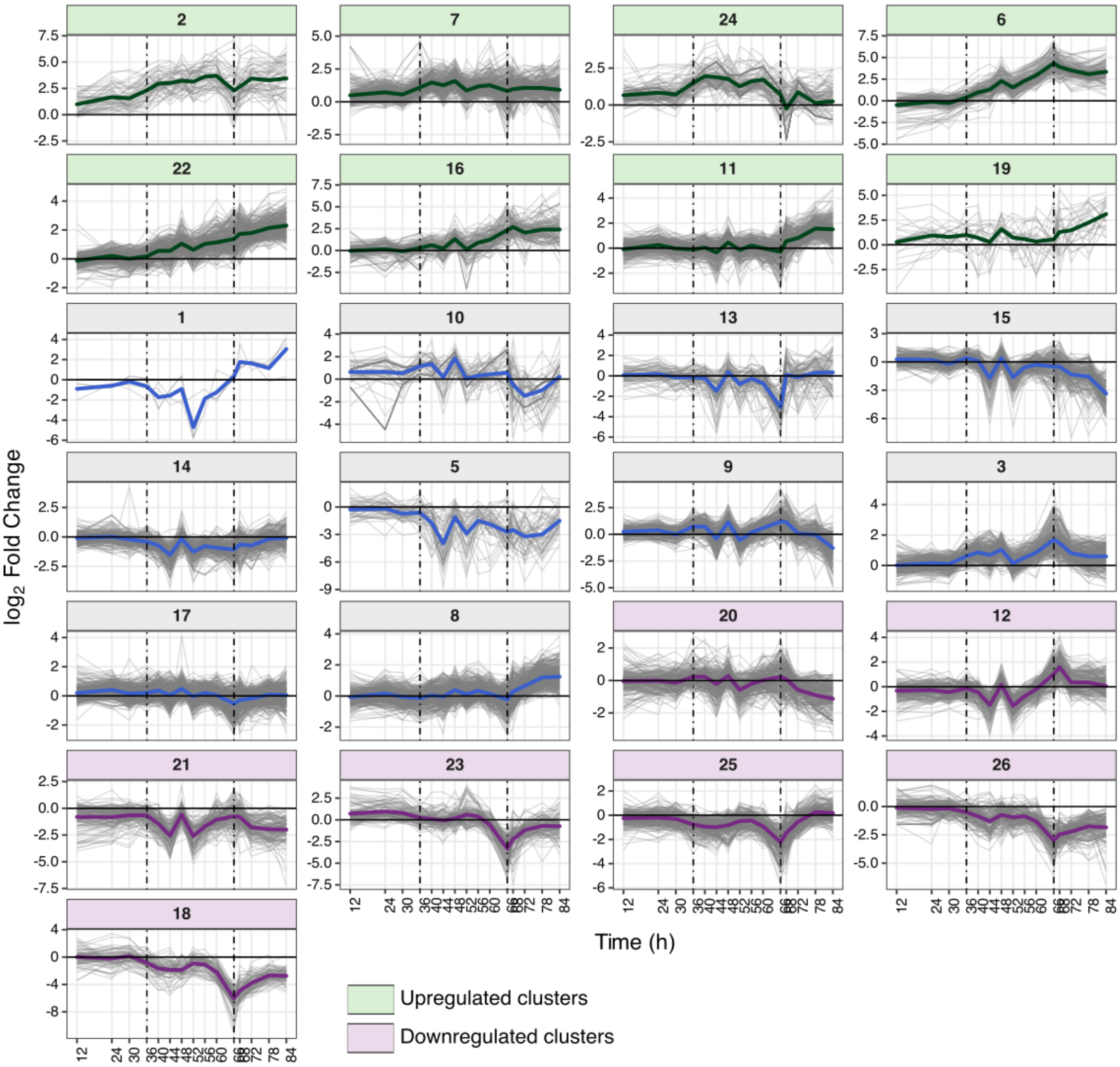



***Supplementary Figure S5.*** *Coexpressed genes grouped into 26 clusters using a c-means soft clustering algorithm implemented in Mfuzz*[6] *. Grey lines are single genes, darker coloured lines represent the average expression profile for each cluster. Generally upregulated clusters have green strips and generally downregulated clusters have purple strips.*

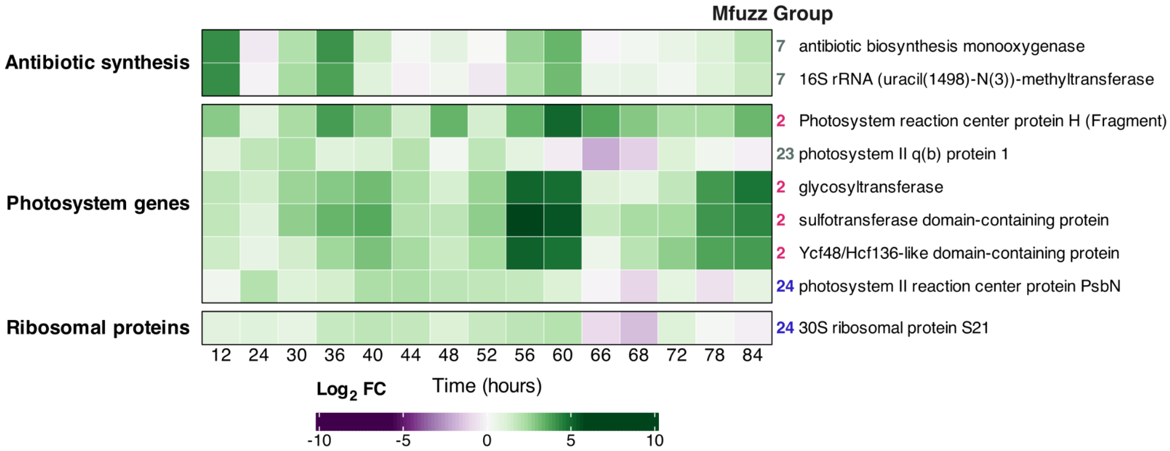



***Supplementary Figure S6.*** *Other early-upregulated gene clusters in Mfuzz groups 2, 7 and 24.*

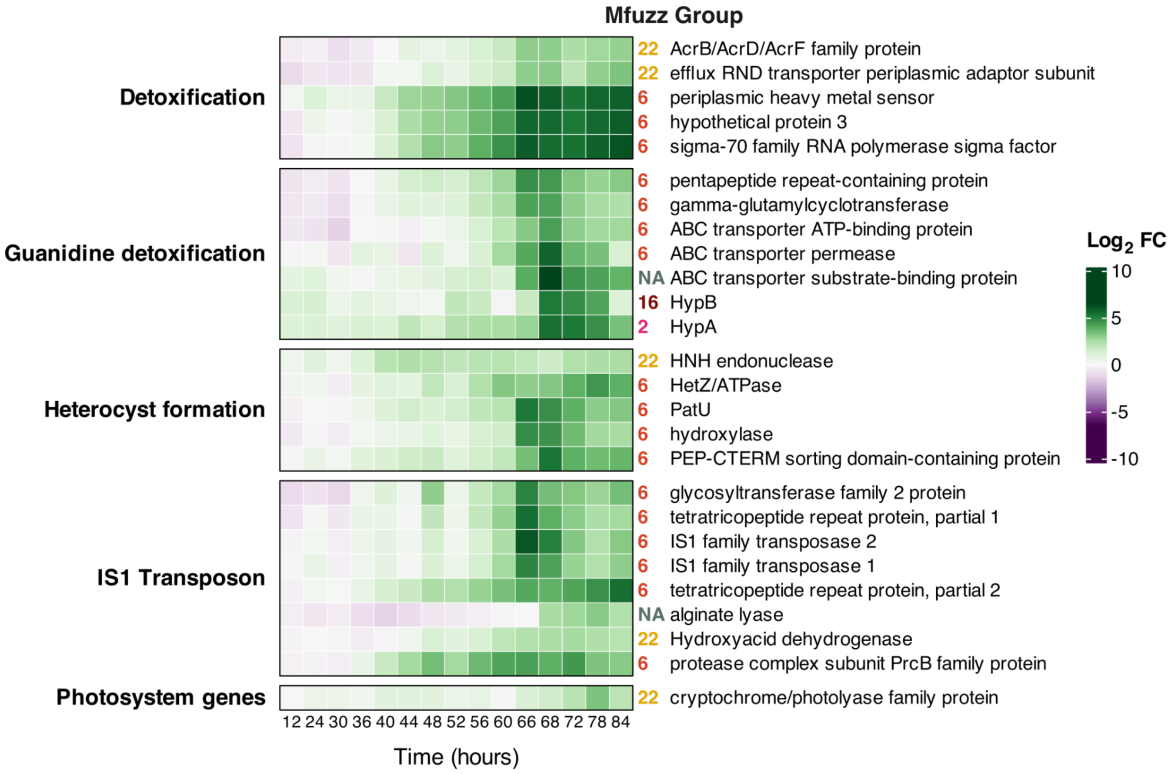



***Supplementary Figure S7.*** *Other mid-to-late upregulated gene clusters in Mfuzz groups 6, 16, and 22.*

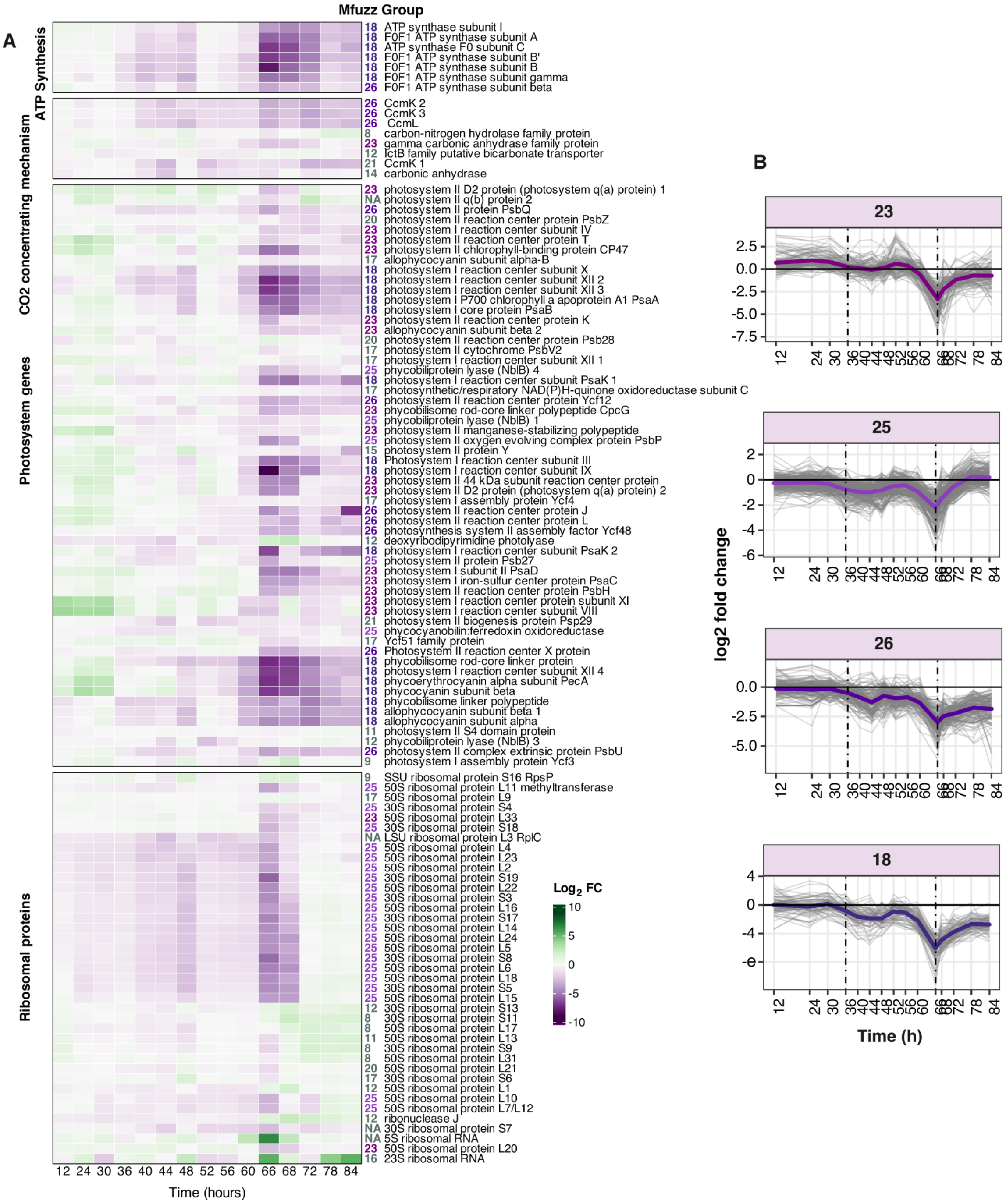


***Supplementary Figure S8.*** *A) Heatmap showing differential expression (log2 fold change) of “downregulated” gene clusters which are related to core cyanobacterial cellular function. B) Four Mfuzz clusters representing the downregulated genes in A. Ccm: carbon concentrating mechanism.*

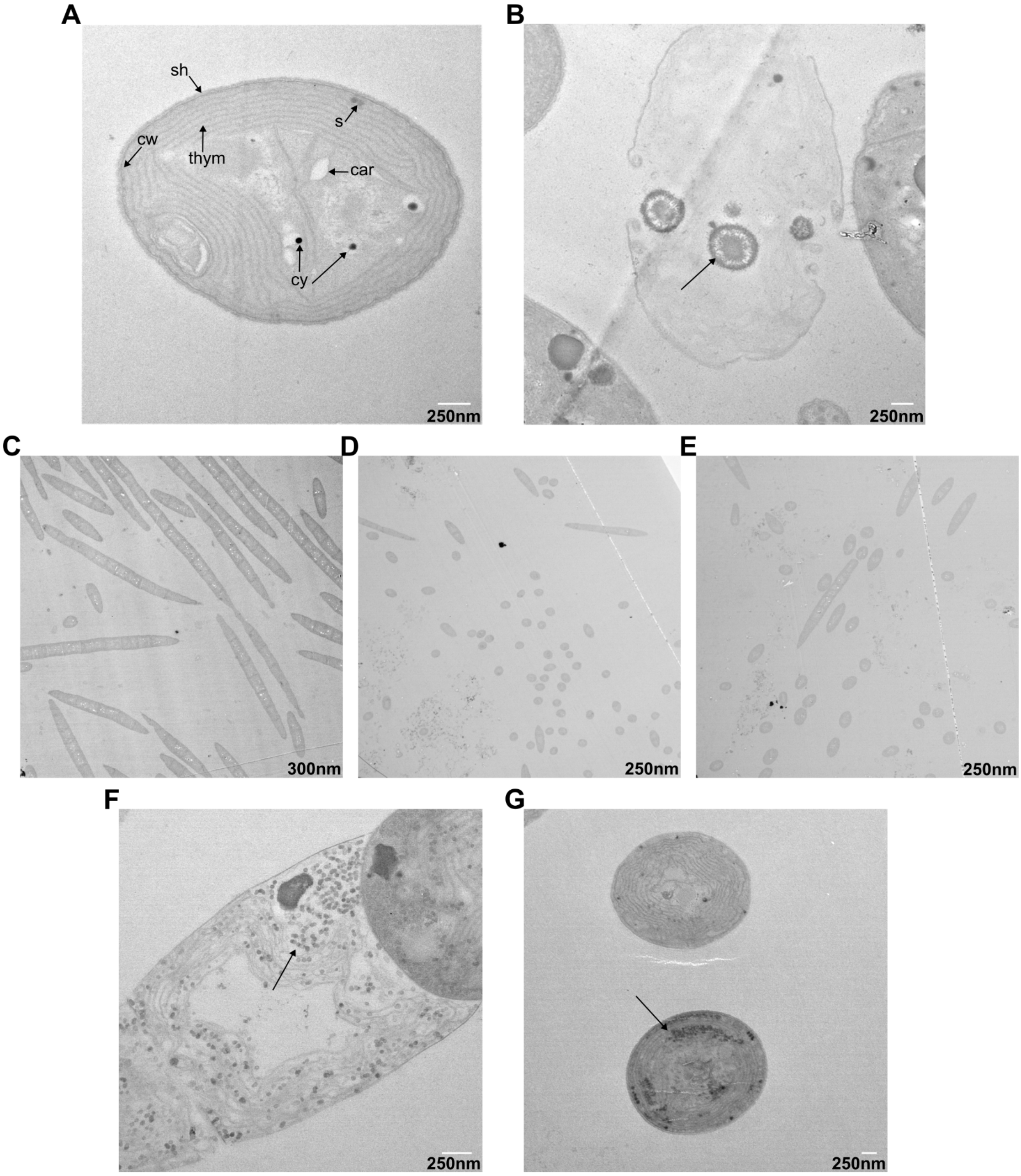



***Supplementary Figure S9.*** *Transmission electron microscopy of chemically-fixed and Epon-embedded* Ca. *S. alkaliphilum cells. Cross-section of a cyanobacterial cell (A); Arrows point to sheath (sh), cell wall (cw), thylakoid membranes (thym), storage molecules (s), carboxysome (car), cyanophycin (cy). Ghost cyanobacterial cell from lysed cell cultures beyond Day 6 (B); arrow points to collapsed cell structures. High-level view of cyanobacterial filaments in Day 0 (C), Day 2 (D) and Day 4 (E). F) Accumulation of dark structures between thylakoid membranes shown by arrows on Day 6. G) Accumulation of ribosomes or glycogen on Day 4. All images were created from samples embedded in Epon resin and cut into thin-sections.*

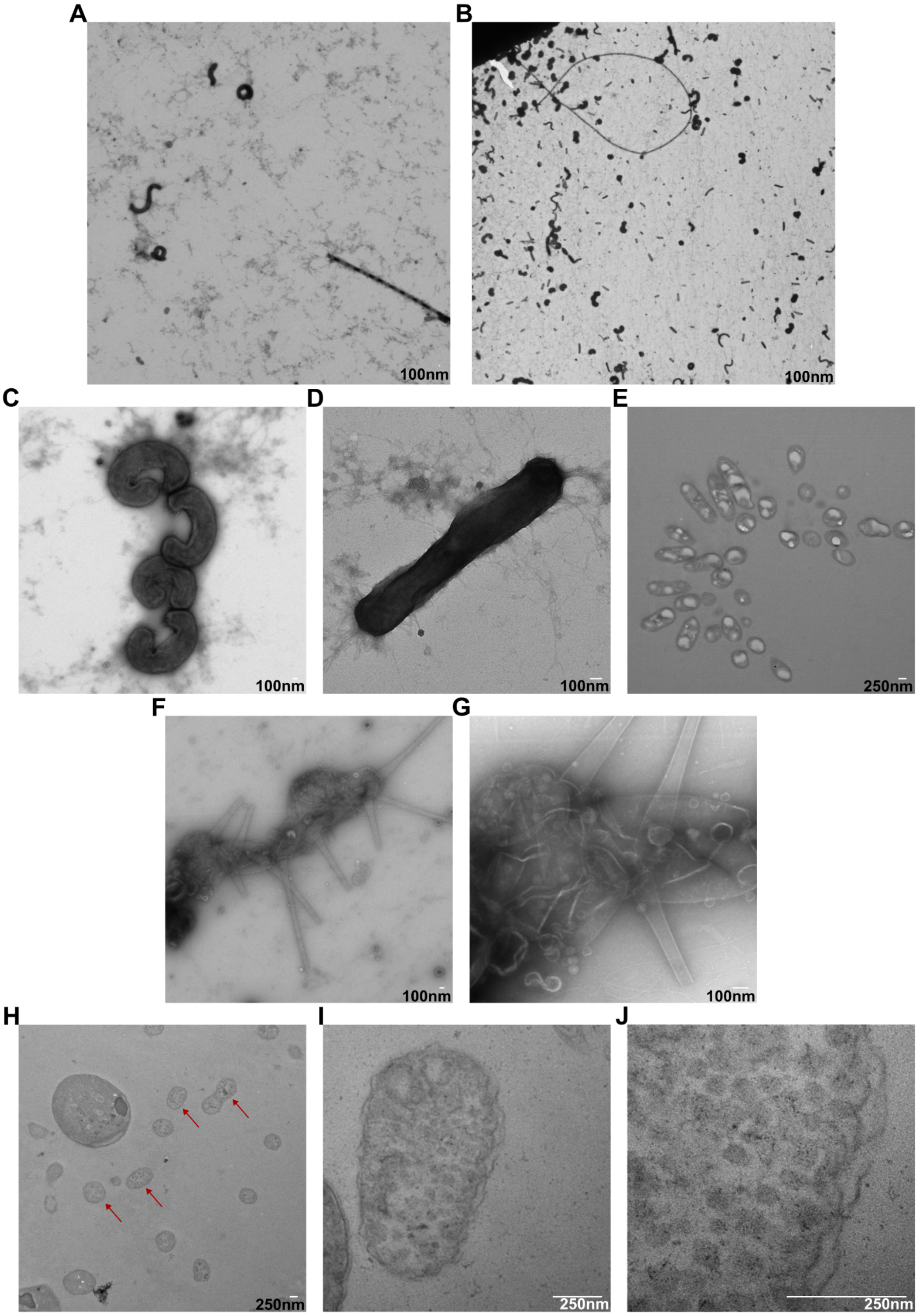


***Supplementary Figure S10.*** *Other bacterial community members shown by either TEM of chemically-fixed and Epon-embedded cells (E, H, I, J) or negative staining (A, B, C, D, F, Gxxxx) in Control (A) and Day 6 (B) samples. Cyclonatronum sp. in the Control sample (C), an unknown bacteria in Day 6 sample (D) and a Phycisphaerales population in Day 4 sample (E). An unknown bacteria infected by viruses (F), with a close up in (G). Other unknown community members infected by viruses in samples beyond Day 6 shown by arrows in (H) with close ups in (I) and (J).*

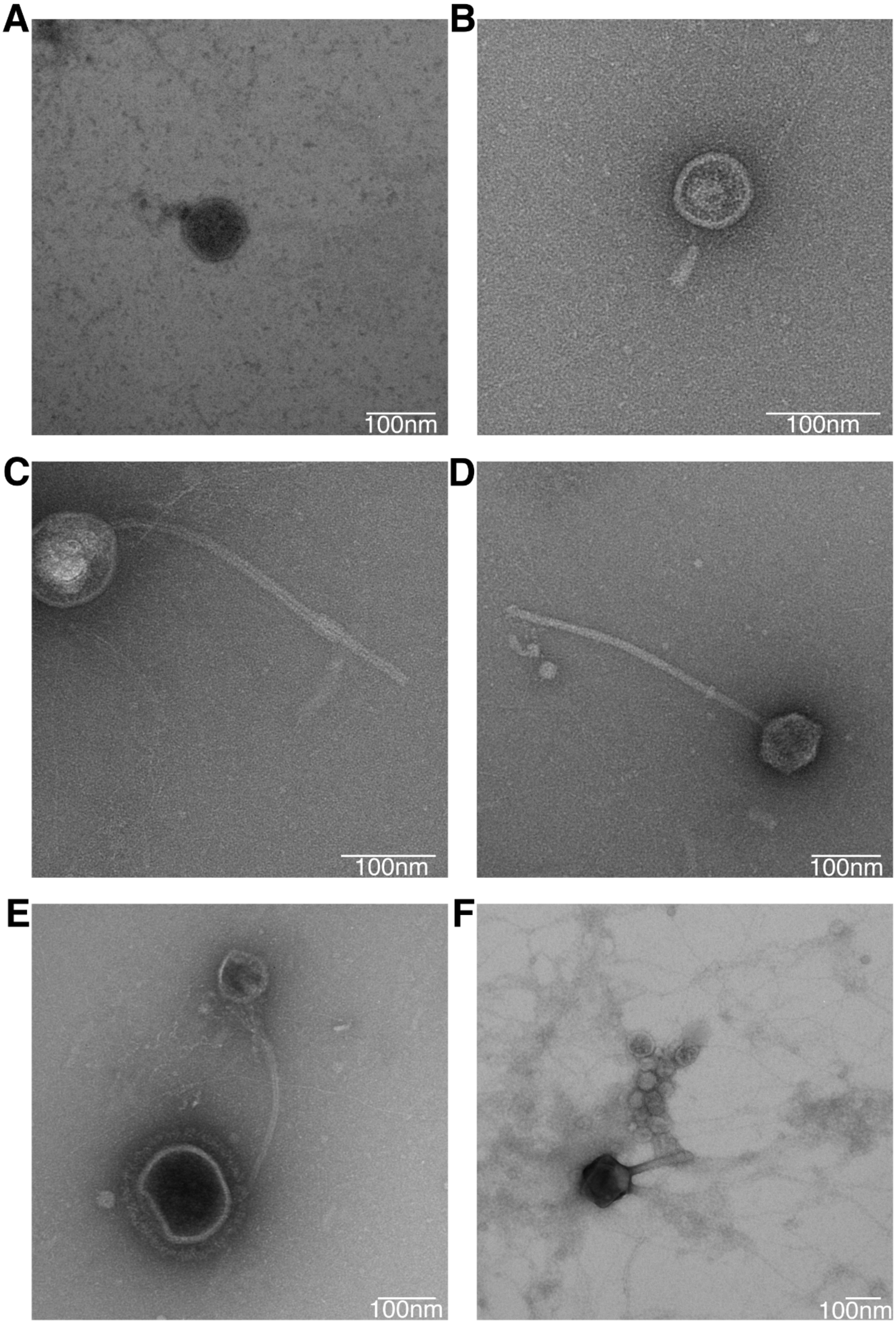


***Supplementary Figure S11.*** *Negative staining of phages with variable morphologies seen in the lysed culture supernatants from samples beyond Day 6 (A, B, C, D, E) and in the Day 6 sample (F). Phage capsids approximately between 50-100 nm.*
